# The potential for cross-species augmentation to improve class-specific variant effect prediction for human epithelial sodium channels

**DOI:** 10.64898/2026.12.22.776032

**Authors:** Alexander Hagg, Noah Plingen, Karen Lizet Luján López, Mike Althaus, Karl N. Kirschner

## Abstract

Because experimental characterization of ion-channel variants is time-consuming, computational predictions can help prioritize missense variants for testing, and indicate if they are gain-of-function, loss-of-function, or no-net-effect changes. However, supervised learning for any given ion channel is currently constrained by the limited number of experimentally characterised variants, particularly when considering data originating from a single species. We investigate whether pooling mouse and human missense-variant data improves variant effect prediction for the epithelial sodium channel. Using a curated set of 296 unique single-site missense variants (71 human, 225 mouse) labelled as gain-of-function, loss-of-function, or no-net-effect, we benchmark ten classifiers across five encodings - four baseline representations (ordinal, one-hot, full-sequence, and engineered features) plus an ablated feature set that omits physicochemical descriptors (*NoPhysChem*) - in a nested cross-validation design that shares identical human test folds across three training conditions: human-only, mouse-only, and mixed human+mouse. Cross-species augmentation specifically rescues the most data-starved classes, with class-specific improvements that are masked when considering only macro-averaged metrics. The best mixed-training configuration (RF with NoPhysChem encoding) exceeds the human-only baseline. However, the aggregate macro *F*_1_ shows no systematic improvement across all configurations, reflecting two distinct masking effects: averaging over configurations hides the gains of the best models, while macro-averaging over classes within each model hides class-specific rescue. The best-performing configurations use a reduced feature set that omits physicochemical descriptors, suggesting that structural and sequential features alone suffice for cross-species transfer. Despite these improvements, overall performance remains below the threshold for reliable predictions; however, our results suggest that cross-species augmentation can improve variant effect prediction models when experimental data on human ion channel variants data is sparse.

**Author summary:** Ion channels are membrane proteins that regulate many physiological processes and whose proper function is essential to human health. Single amino acid substitutions (i.e., missense variants) can either increase a channel’s function, decrease it, or have no effect. Understanding the functional consequence of a gene variant is essential for tailoring therapy to individual genetic variants and hence precision medicine. Because functional ion channel characterization with electrophysiological techniques is time-consuming and labor-intensive, computational models are valuable for prioritizing which variants to test experimentally. However, training reliable models for a specific ion channel is often stymied by the scarcity of experimental data.

In our work, we curated a dataset for the epithelial sodium channel (ENaC) from published electrophysiological studies. Using these data, we tested whether pooling experimental measurements from mice and humans could improve predictions of how amino acid changes alter human ENaC function. We found that cross-species data (i.e., from mice) gave the models a meaningful boost, and that simple structural and sequence information worked best for transferring knowledge between species. Although these models are not yet accurate enough for unequivocal predictions, our approach provides a starting framework for ENaC variant effect prediction and strengthens the concept of using cross-species data to stretch limited experimental missense datasets.

## Introduction

Channelopathies are diseases that result from ion channel malfunction. Often, the etiologies are mutations in ion channel-coding genes, leading to amino acid substitutions that can either decrease (loss-of-function; LoF) or increase (gain-of-function; GoF) ion channel activity. However, not every substitution necessarily alters an ion channel’s function. Therefore, genetic information alone is not sufficient to identify a variant as a disease-causing mutation. Despite advances in automated two-electrode voltage-clamp [1–3] and patch-clamp [4–6] technologies, functional electrophysiological characterisation of variant ion channels remains time-consuming and expensive. Consequently, the rapid discovery of novel gene variants continues to outpace our capacity for functional characterisation. To help overcome this limitation, computational variant effect predictions (VEPs) have emerged as important tools to assess the likely functional impact of amino acid substitutions [7–11].

We generated a protein-specific model to predict the functional effect of a single amino acid mutation (i.e., missense) in the epithelial sodium channel (ENaC), a non-voltage gated, sodium-selective ion channel. The heterotrimeric ENaC is canonically composed by three homologous subunits, *α*, *β* and *γ*, which are encoded by the genes *SCNN1A*, *SCNN1B* and *SCNN1G*, respectively [12]. In the kidney, ENaC is present in the aldosterone-sensitive nephron where it mediates the reabsorption of sodium ions from pre-urine to match dietary sodium intake with its excretion rate [13]. Furthermore, sodium reabsorption facilitates potassium excretion, demonstrating ENaC’s prominent role in electrolyte homeostasis. Altered ENaC activity is associated with severe human diseases. For example, GoF mutations in ENaC-coding genes cause Liddle syndrome (LS) a form of secondary hypertension and hypokalemia, whereas LoF mutations cause pseudo-hypoaldosteronism type 1, characterised by renal salt wasting and hyperkalemia [13]. Thus, predicting the functional impact of amino acid substitutions in ENaC-coding genes using VEPs holds high physiological and clinical relevance.

Because GoF mutations cause Liddle syndrome and LoF mutations cause pseudohypoaldosteronism type 1, a binary pathogenicity prediction that cannot separate GoF from LoF is insufficient; a three-class predictor that distinguishes gain-of-function, loss-of-function, and no-net-effect is therefore required. Existing VEPs fall into three methodological categories [14] – sequence-based features (e.g., SIFT [15, 16]), sequence- and structure-based features (e.g., PolyPhen-2 [17]), and ensemble-based meta predictors (e.g., REVEL [18]). These general-purpose VEPs perform binary classification (pathogenic vs. benign) and cannot distinguish GoF from LoF. The challenge is compounded for transmembrane proteins, which are subject to the unique physicochemical constraints of the lipid bilayer [19]. While broad transmembrane protein databases and predictors (e.g., MutHTP [20], Pred-MutHTP [14], TMSNP [21]) have been developed, no dedicated VEP currently exists to distinguish between the opposing GoF and LoF mechanisms in ENaC.

Closest to this goal are ion-channel-specific machine-learning approaches trained on electrophysiological data, which have shown promise in predicting the direction of functional change in voltage-gated potassium [22], sodium, and calcium channels [23]. Boßelmann et al. extended this work by incorporating phenotypic information via multi-task multi-kernel support-vector machines [9]. A common limitation of these supervised methods is data scarcity; experimental characterization of ion channel variants is laborious, and publicly available datasets for any single channel family rarely exceed a few hundred variants.

Several curated datasets have emerged to support the functional classification of missense variants in voltage-gated ion channels. The largest single-family dataset was created by Boßelmann et al. for potassium channels, cataloging 782 unique variants across 19 human and fruit fly (i.e., Shaker, KCNAS) channels, comprising 165 GoF, 544 LoF and 73 no-net-effect (NnE) variants [22]. The largest multi-family dataset was curated by Heyne et al., which combines human sodium and calcium channel data, consisting of 309 GoF and 518 LoF variants [23]. Focusing specifically on sodium channels, Boßelmann et al. compiled 375 unique variants in 9 human channels, containing 164 GoF and 211 LoF variants [9].

Within the functionally diverse degernin (DEG)/ENaC protein superfamily, ENaC is found only in vertebrates and has unique biophysical and regulatory properties. For example, unlike most of the other DEG/ENaC ion channels, ENaC is constitutively active and exhibits very high sodium selectivity. Furthermore, it has characteristic extracellular “Gating Relief of Inhibition by Proteolysis” (GRIP) domains that couple processing of the channel’s *α*- and *γ*-subunits by intra- and extracellular proteases to channel open probability [24]. These vertebrate-specific and unique functional properties are only found in ENaC and thereby limit its functional comparability to DEG/ENaC ion channels from other taxa, resulting in data scarcity for this protein.

Nevertheless, cross-species data augmentation from less distant taxa offers a possible solution to the data scarcity problem. While evolutionary divergence and lineage-specific functional changes often complicate direct orthology-based translation, recent reviews highlight that modern computational strategies can successfully bypass these barriers by using machine learning to transfer functional, phenotype, and disease-related annotations across species [25]. In network biology, joint representations from multiple species have improved gene classification accuracy [26]. The high sequence identity between human and mouse ENaC subunits (i.e., 78%, 83% and 85% amino acid identity for the *α*-, *β*- and *γ* subunits respectively [27]) provides a biological rationale for such cross-species augmentation. Orthology-based transfer is not guaranteed, however, because lineage-specific functional divergence can alter the phenotypic consequences of conserved mutations. A controlled transfer experiment is therefore needed to determine whether mouse data actually improve human prediction. Such a systematic evaluation of whether mouse variant annotations can be leveraged to improve prediction accuracy for human ion channels, to our knowledge, has not been reported.

Here, we present a GoF/NnE/LoF VEP for ENaC. We hypothesize that augmenting the limited human variant data with mouse data will improve prediction performance for human ENaC mutations. Four main contributions can be highlighted. First, we provide a curated dataset of 296 unique single-amino-acid missense variants across all three ENaC subunits (i.e., *α*, *β* and *γ*), gathered from 26 published studies and mapped to the human cryo-EM-derived structure (6BQN [28]) to harmonize mouse (225 samples) and human (71 samples) functional data. Second, we implement a species-transfer cross-validation protocol with shared human test folds across human-only, mouse-only and mixed training conditions, enabling paired statistical comparisons. Third, we provide a systematic benchmarking of ten classifiers and five encoding strategies – four baseline representations ranging from simple ordinal labels to rich feature vectors, plus an ablated feature set that omits physicochemical descriptors (*NoPhysChem*) – for a three-class ENaC VEP. Finally, we show that the best configurations use a reduced feature set that omits physicochemical descriptors, indicating that structural and sequential features alone suffice for cross-species transfer, and that the contribution of physicochemical features is model-dependent.

## Methods

### Dataset

#### Curation and Preprocessing

We compiled a dataset of 296 unique single-amino-acid substitution variants across all three ENaC subunits (*α*, *β*, *γ*) by aggregating functional mutagenesis data from 26 published studies [29–54]. The substitutions included both naturally occurring variants and experimentally generated substitutions from structure-function studies. We included only studies with electrophysiological data obtained from two-electrode voltage-clamp recordings of ENaCs heterologously expressed in *Xenopus laevis* oocytes. The effect of the variants (GoF, LoF or NnE) was assessed with either ENaC-mediated whole-cell currents or Na^+^ self-inhibition, an autoregulatory mechanism of ENaC that couples its open probability to the extracellular Na^+^ concentration. The latter was included as a readout since substitutions reducing or enhancing Na^+^ self-inhibition cause GoF or LoF, respectively. We provide this curated dataset as an open-access resource, deposited at Zenodo: https://doi.org/10.5281/zenodo.25483259. We retained only mutations involving a single substitution at an unambiguously specified sequence position.

#### Conflicting Annotations

The original dataset contained 362 entries, but 76 records shared an identical tuple – defined as (species, subunit, position, wild-type amino acid, variant amino acid) – with at least one other entry, but carried a contradictory functional label. These conflicts likely reflect genuine context-dependence results (e.g., differences in expression system, temperature, or assay protocol) rather than simple data-entry errors. All duplicate records – defined as those sharing an identical mutation-identity tuple, regardless of label agreement or conflict – were resolved by retaining the single most reliable entry and removing all others. This serves two purposes: it prevents the same physical variant from artificially inflating the effective sample size, and it removes conflicting training instances where identical feature vectors yield opposing class labels, which would introduce irresolvable noise. This deduplication step reduces the 362 entries to the final dataset of 296 unique variants used in all experiments (the 76 non-unique records reduced to 10 unique entrees).

#### Species and Subunit Composition

The final dataset contains 71 human and 225 mouse variants, a 24.0:76.0% ratio. The strong species imbalance originates primarily from a series of systematic alanine- and cysteine-scanning mutagenesis experiments in mouse ENaC [38, 41, 42, 44, 47, 49, 53] that collectively covered large consecutive stretches of the extracellular domain, yielding dense, contiguous variant series that are absent from the human data. By subunit, the *α* subunit contributes the largest share (*n* = 141, 47.6 %), followed by *γ* (*n* = 102, 34.5 %) and *β* (*n* = 53, 17.9 %). In total, the dataset spans 251 unique sequence positions across the three subunits.

#### Class Distribution and Imbalance

The dataset is moderately imbalanced (Table 1). Substitutions causing strong LoF such as complete absence of ENaC expression would not be susceptible for electrophysiological investigations and may therefore explain the class imbalance of the dataset. Adding the mouse data degrades the class imbalance but adds twice as many samples to the most underrepresented class LoF.

**Table 1.** Class distribution (count and percentage) of the curated dataset used in all experiments, for the human-only, mouse-only, and mixed (human + mouse) training sets. Classes: LoF = loss-of-function, NnE = no-net-effect, GoF = gain-of-function. Percentages are relative to the total within each set.

|  | Human-only |  | Mouse-only |  | Mixed |  |
| Class | *n* | % | *n* | % | *n* | % |
|---|---|---|---|---|---|---|
| LoF | 15 | 21.13 | 30 | 13.33 | 45 | 15.20 |
| NnE | 26 | 36.62 | 112 | 49.78 | 138 | 46.62 |
| GoF | 30 | 42.25 | 83 | 36.89 | 113 | 38.18 |
| Total | 71 | 100.00 | 225 | 100.00 | 296 | 100.00 |

In the final dataset, functional effects are distributed across three classes: GoF (*n* = 113, 38.2%), NnE (*n* = 138, 46.6%), and LoF (*n* = 45, 15.2%). Due to the class imbalance, all classification experiments report the macro-averaged *F*_1_ score, ensuring that each class contributes equally to the performance metric regardless of sample size, as well as class-specific *F*_1_ scores. Stratified cross-validation folds was also employed to maintain consistent class ratios across all training and test splits. Target labels are mapped to integers for classification: LoF = -1, NnE = 0, GoF = 1.

### ENaC Structures

The 6BQN [28] structure of ENaC has since been refined with the higher-resolution 6WTH [24] structure, which however is less complete than 6BQN because it resolves only the extracellular domain and lacks the transmembrane helices. We also created a hybrid 6WTH_6BQN structure, which combines the backbone of 6BQN with loop regions from the higher-resolution 6WTH [24] structure. Evaluating all three templates (6BQN, 6WTH, and the hybrid 6WTH_6BQN) allowed us to examine the trade-off between residue coverage and coordinate resolution when computing structural features (i.e., relative solvent accessibility (RSA), local packing, secondary structure, and B-factors), and to test whether cross-species transfer depends on the choice of cryo-EM template. Figure 1 visualises the residue-level coverage of the three PDB structures across the ENaC subunits. The cryo-EM-derived structure of human ENaC at 3.90 Å resolution (6BQN [28]) provides broad coverage of the transmembrane and extracellular domains but leaves unresolved flexible regions, particularly in the N- and C-terminal intracellular domains. The higher-resolution structure (6WTH, 3.06 Å) resolves additional residues in structured extracellular regions, but lacks the transmembrane domain.

**Fig 1.**
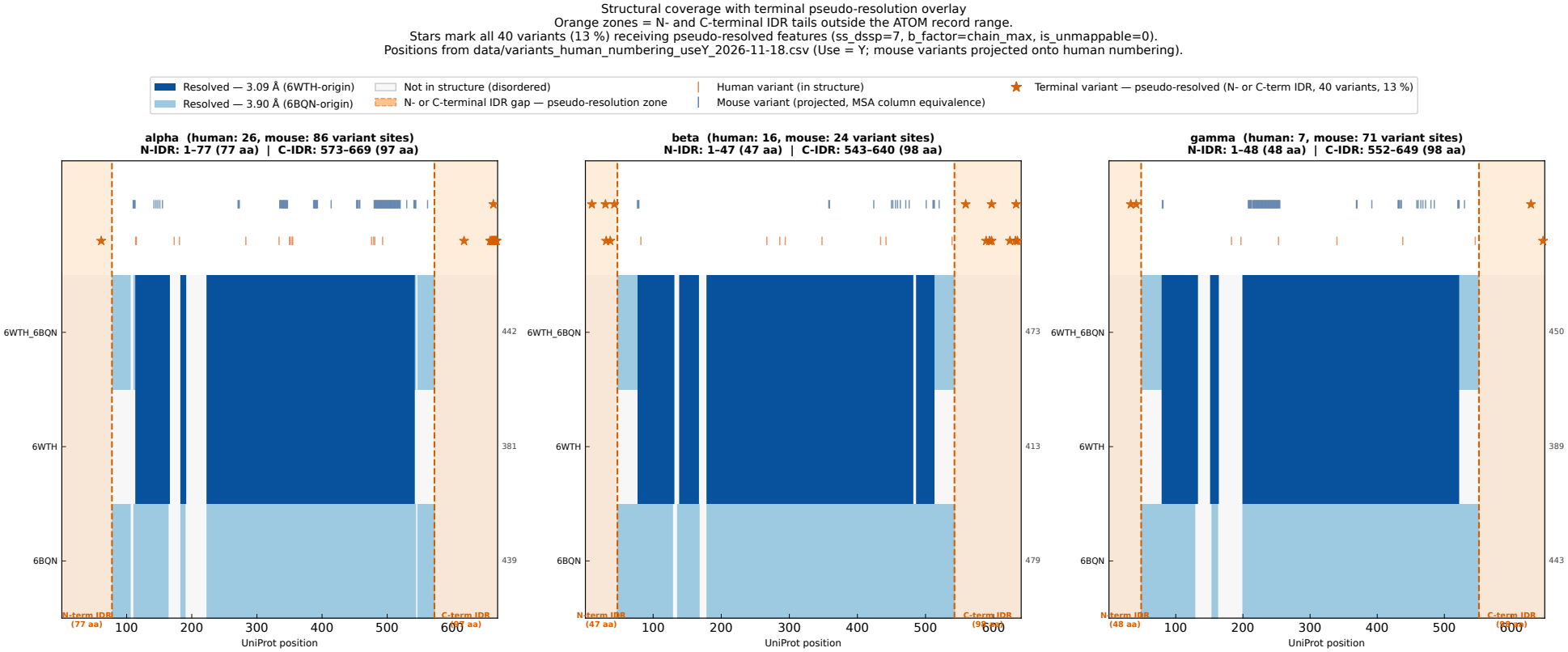
Structural coverage of three ENaC PDB structures (6BQN, 6WTH, and the hybrid 6WTH_6BQN) across the *α*, *β*, and *γ* subunits. Dark blue indicates residues resolved at 3.06 Å resolution (6WTH-origin), light blue indicates residues resolved at 3.90 Å (6BQN-origin), and white indicates unresolved residues. Orange shaded zones at the termini represent intrinsically disordered regions that received a pseudo-resolution assignment. Orange vertical ticks show human variant positions; blue ticks show mouse variant positions (mapped to the human reference frame). Stars denote terminal-zone variants with pseudo-resolution.

### Sequence Encodings

To turn variants of ENaC into a computer-readable form, we evaluated five different encodings: four baseline representations (Ordinal, One-hot, Full-sequence, and Engineered features) together with an ablated feature set that omits the physicochemical descriptors (*NoPhysChem*).

1. **Ordinal:** A four-dimensional vector representing the mutation position, integer-encoded wild-type and variant amino acids, and a binary species indicator (0 = human; 1 = mouse).
2. **One-hot:** A 43-dimensional binary vector representing the amino acid identity at the mutation site, with 1 bit describing the mutation position, 20 bits describing the amino acid in the wild type, 20 bits for the variant, and two features to describe the species.
3. **Full-sequence:** Padded 699-dimensional integer-encoded sequence that represents the entire mutant protein’s primary structure.
4. **Engineered features:** A comprehensive 50-dimensional vector integrating physicochemical (Δ_physio._ = 33), structural (n = 8), and sequential/evolutionary (n = 9) descriptors. Continuous features are standardised with a RobustScaler fitted on training data only; categorical features are one-hot encoded. A full description of these features is described in the next subsection.
5. **NoPhysChem:** An ablated variant of the engineered feature set in which the 33 physicochemical descriptors are omitted, retaining only the structural (n = 8) and sequential/evolutionary (n = 9) features, yielding a 17-dimensional vector.

### Feature Description

#### Structural

We used the 6BQN [28] structure of ENaC as the primary structural template, and applied the identical feature-extraction pipeline to the 6WTH [24] and hybrid 6WTH_6BQN structures to assess template sensitivity. Each structure was parsed using BioPython’s MMCIFParser [55]. Since UniProt [56] reference sequences and PDB coordinates use different numbering, each subunit’s UniProt sequence (*α*: P37088, *β*: P51168, *γ*: P51170) was aligned to the corresponding PDB chain sequence (chains A, B, and C, respectively) using BioPython’s PairwiseAligner in global mode with the BLOSUM62 [57] substitution matrix. Residues that could not be mapped (e.g., disordered termini absent from the electron density) were assigned a binary *unmappable* indicator (see Imputation below).

Mouse variant positions were mapped to the human reference frame via a multiple sequence alignment (MSA) of the six wildtype ENaC sequences (i.e., human and mouse × *α*, *β*, *γ*) constructed with Clustal Omega. [58] The aligned position index was used for all subsequent structural look-ups.

The following per-residue structural features were computed at each mapped position:

- **RSA (1 feature):** The accessible surface area (ASA) was obtained from a Define Secondary Structure of Proteins (DSSP) dictionary (make_dssp_dict) and normalised by the theoretical maximum ASA values of Tien et al. [59] (RSA = ASA*/*MAX_ASA).
- **Secondary structure (4 features):** The DSSP eight-state assignment (i.e., H = *α*-helix, B = *β*-bridge, E = extended strand, G = 3_10_-helix, I = *π*-helix, T = turn, S = bend, − = loop/unassigned) is encoded twice at complementary resolutions. An integer-encoded feature preserves the full eight-class information (H→0, B→1, … , − →7). In addition, three binary flags aggregate the eight classes into coarser groups: *helix* (H, G, I), *sheet* (E, B), and *coil* (T, S, −, and any other code). Unmappable positions default to coil (i.e., helix = 0, sheet = 0, coil = 1). The integer-encoded feature receives a value of 0 via generic missing-value imputation, which coincides with the code for *α*-helix; however, the concurrent is_unmappable indicator (set to 1) allows models to distinguish these positions from genuinely helical residues.
- **Local packing (C***_β_* **density) (1 feature):** The number of C*_β_* atoms within a 10 Å radius of the site residue’s C*_β_* atom, computed via a scipy.spatial.cKDTree spatial index. For glycine, the C*_α_* atom was used in place of C*_β_*.
- **B-factor (1 feature):** Isotropic temperature factor from the experimental PDB coordinate file.
- **Unmappable indicator (1 feature):** A binary flag for residues absent from the resolved structure (is_unmappable indicator).

These eight per-residue features constitute the structural feature group. For residues absent from the resolved structure, the following sentinel values were used: RSA = 1.0 (fully exposed, typical of disordered regions) and C*_β_* density = 0. B-factor values for unmappable positions were imputed with the median B-factor of the corresponding PDB protein chain.

#### Physicochemical

For each substitution, amino acid property features were computed to capture the biophysical difference between wild-type and variant residues. Eleven physicochemical and structural propensity scales were drawn from the AAIndex database [60] and from literature [61–63]: hydrophobicity [64], polarity [65], volume [66], molecular weight [67], net charge [68], isoelectric point [69], aromaticity (binary indicator: 1 for Phe, Trp, His and Tyr; 0 otherwise), *α*-helix propensity [70], bulkiness [69], flexibility [71], and *β*-sheet propensity [70]. For each scale, the wild-type value, variant value, and signed change (Δ_physio._) were recorded, yielding 11 × 3 = 33 physicochemical features.

#### Sequential

The following nine features were used to capture sequence context and evolutionary information:

- **BLOSUM62 substitution scores (2 features):** The raw and min-max normalised BLOSUM62 log-odds score for the wild-type → variant substitution, obtained from BioPython’s substitution-matrix module (Bio.Align.substitution_matrices).
- **Species indicator (2 features):** One-hot encoded (human, mouse).
- **Subunit indicator (3 features):** One-hot encoded (α, β, γ).
- **Normalised position (1 feature):** Mutation position within the subunit sequence, normalised to [0, 1] by dividing by the total sequence length.
- **MSA-aligned position (1 feature):** Position index from the Clustal Omega alignment described above.

### Models

The following ten classifiers spanning different model families were selected to provide a broad coverage of the bias–variance spectrum: [72] Logistic Regression (LR) [73], *k*-Nearest Neighbours (KNN) [74], SVM with linear kernel (SVM-linear) [75], SVM with RBF kernel (SVM-RBF) [76], Gaussian Naïve Bayes (GNB) [77], Random Forest (RF) [78], LightGBM [79], XGBoost [80], CatBoost [81], and a Multilayer Perceptron (MLP). [82, 83]

Where supported, balanced class weighting was enabled to mitigate the class imbalance in the dataset (class_weight=‘balanced’ for LR, SVM-linear, SVM-RBF, RF and LightGBM; auto_class_weights=‘Balanced’ for CatBoost). XGBoost, KNN, GNB, and MLP do not natively support class weighting. Models sensitive to feature scale (i.e., LR, SVM-linear, SVM-RBF, KNN and MLP) were preceded by scikit-learn’s RobustScaler, fitted on training data only. Tree-based models (i.e., RF, LightGBM, XGBoost and CatBoost) and GNB were trained on unscaled features. Hyperparameters were optimised using Optuna’s Tree-structured Parzen Estimator (TPE) sampler with 50 trials per inner cross-validation loop. [84] Optuna trials ran sequentially to avoid nested parallelism; within each trial, cross-validation folds were distributed across available CPU cores via scikit-learn’s cross_val_score (n_jobs). The complete hyperparameter search spaces for all ten models are listed in S8 Table.

### Species-Transfer Cross-Validation

To enable direct comparison of the three training conditions on identical test data, we designed a species-transfer cross-validation protocol:

1. The 71 human variants are split into 5 stratified folds using scikit-learn’s StratifiedGroupKFold with positional grouping. In each outer fold, ∼14–15 human variants serve as the test set. The held-out human test variants are excluded from all three training sets.
2. Three models are then trained for each fold:

- **Human-only**: 56 human training variants (i.e., ⌊4*/*5 × 71⌋).
- **Mouse-only**: all 225 mouse variants.
- **Mixed**: 56 human training variants + 225 mouse variants (281 total).
3. All three models are evaluated on the *same* human test fold, enabling paired comparisons.

The inner loop uses 3-fold stratified cross-validation (CV) for hyperparameter tuning (i.e., 50 Optuna TPE trials per fold). Each experiment is repeated with 50 random seeds (reported in the SI material) for statistical convergence. Predictions are averaged across the 5 outer folds for each seed, yielding 250 paired seed-averaged scores per model (5 folds × 50 seeds).

### Reference Classifiers (i.e. Baselines)

To contextualise model performance, we derive two naïve baselines from the class distribution of the 71 human variants (*p*_LoF_ = 21.13%, *p*_NnE_ = 36.62%, *p*_GoF_ = 42.25%). Model performance is assessed using the macro-averaged F_1_ score as the main metric throughout this work, ensuring that each of the three classes are weighted equally regardless of prevalence. As a baseline for comparison, a uniform random classifier would predict each class with a probability of 0.33, leading to macro 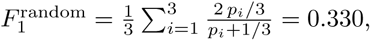 while a majority-class classifier would predict only gain-of-function and produce macro 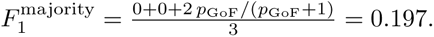

### Statistical Testing

Statistical significance of performance differences between training conditions is assessed with the two-sided Wilcoxon signed-rank test applied to the 10 paired seed-averaged macro F_1_ scores per configuration, where each seed value represents an average over the 5 outer folds. A configuration is considered significantly improved (or degraded) if *p <* 0.05 and the mean difference Δ *>* 0 (or Δ *<* 0).

### Python Libraries

The coding pipeline was implemented in Python 3.12 with scikit-learn (≥1.3) [85] for models and evaluation, Optuna (≥3.3) [84] for Bayesian hyperparameter optimisation, LightGBM (≥4.0), [79] XGBoost, [80] and CatBoost [81] for gradient-boosted tree models. BioPython (≥1.81) [55] was used for sequence input and output, MSA parsing, BLOSUM62 matrix retrieval, pairwise alignment, and PDB/mmCIF parsing. NumPy (≥1.24) [86], SciPy (≥1.11) [87] and pandas (≥2.0) [88, 89] were used for numerical computation and data handling. A reproducible Conda environment specification (environment.yml) and the full source code are publicly available at https://github.com/m3-center/VEP_ENaC.

## Results

When adding mouse data to the training set, across all 50 configurations (i.e., mixed model × encoding), the overall mean change in macro *F*_1_ is +0.016 (median Δ = +0.010), but large differences between encodings appear, which we discuss in the next subsection. Table 2 summarises the main results, with complete results provided in the Supporting Information S3 Table. When trained exclusively on human data, RF with NoPhysChem encoding achieves the highest macro *F*_1_ (0.510 ± 0.125). The same model-encoding combination performs even better when mouse data are included in training (mixed training), yielding an overall best result of 0.545 ± 0.122. In regards to the highest improvement achieved when adding mouse data, the XGBoost model yields an *F*_1_ improvement of +0.112.

**Table 2.** Mouse-only and mixed vs. human-only training: mean macro F_1_ under human-only, mouse-only and mixed training for each model-encoding combination (*n* = 10 seed-averaged pairs per condition; *α* = 0.05). Only mouse and mixed values that differ significantly from human (*p <* 0.05) are shown; non-significant mouse and mixed values are replaced by a dash (–). Significant improvements are shown in bold; significant degradations are italicised. The *Mean* and *Median* rows and summarise each encoding column across all models.

|  | Ordinal |  |  | Onehot |  |  | FullSeq |  |  | Features |  |  | NoPhysChem |  |  |
| Model | human | mouse | mixed | human | mouse | mixed | human | mouse | mixed | human | mouse | mixed | human | mouse | mixed |
|---|---|---|---|---|---|---|---|---|---|---|---|---|---|---|---|
| LR | 0.26 | **0.37** | **0.31** | 0.20 | **0.35** | **0.27** | 0.28 | **0.31** | **0.32** | 0.38 | *0.36* | *0.34* | 0.39 | - | *0.36* |
| SVM-Lin | 0.26 | **0.36** | **0.33** | 0.29 | **0.31** | - | 0.28 | *0.23* | **0.31** | 0.32 | **0.38** | **0.37** | 0.34 | - | - |
| SVM-RBF | 0.42 | *0.22* | *0.34* | 0.36 | *0.21* | *0.34* | 0.30 | *0.18* | - | 0.31 | **0.38** | **0.42** | 0.32 | **0.37** | **0.39** |
| KNN | 0.45 | *0.41* | *0.43* | 0.48 | *0.43* | *0.45* | 0.31 | - | - | 0.36 | **0.47** | **0.46** | 0.44 | - | **0.54** |
| GNB | 0.34 | **0.36** | - | 0.33 | - | - | 0.27 | *0.21* | *0.23* | 0.40 | - | - | 0.40 | **0.47** | *0.32* |
| RF | 0.35 | - | *0.32* | 0.30 | - | - | 0.28 | **0.30** | - | 0.36 | **0.38** | **0.37** | 0.51 | *0.45* | **0.55** |
| LightGBM | 0.34 | - | - | 0.36 | *0.29* | - | 0.25 | *0.19* | **0.31** | 0.37 | **0.41** | - | 0.40 | **0.46** | **0.43** |
| XGBoost | 0.34 | *0.30* | **0.36** | 0.33 | *0.24* | **0.38** | 0.28 | *0.21* | **0.29** | 0.36 | **0.39** | **0.39** | 0.37 | **0.45** | **0.48** |
| CatBoost | 0.32 | - | **0.35** | 0.33 | *0.27* | *0.31* | 0.27 | *0.24* | **0.30** | 0.38 | **0.41** | - | 0.47 | - | - |
| MLP | 0.30 | - | **0.32** | 0.31 | *0.28* | - | 0.28 | *0.23* | - | 0.35 | - | **0.38** | 0.41 | - | **0.45** |
| Mean | 0.34 | 0.33 | **0.35** | 0.33 | *0.30* | 0.33 | 0.28 | *0.24* | **0.29** | 0.36 | **0.39** | **0.39** | 0.40 | **0.43** | **0.43** |
| Median | 0.34 | 0.34 | **0.34** | 0.33 | *0.29* | 0.33 | 0.28 | *0.23* | **0.30** | 0.36 | **0.38** | **0.38** | 0.40 | **0.45** | **0.44** |

### Encoding Comparison

The encoding comparison matrix (Figure 2) reveals a clear hierarchy among the encoding schemes. The feature encoding consistently outperforms all other encodings across all three classes and protein templates (more on the ablated “NoPhysChem” encoding in the next Subsection). This advantage is statistically significant (Wilcoxon signed-rank test, *α* = 0.05) for the majority of pairwise comparisons. Results for all protein templates are shown in S3 Fig.

**Fig 2.**
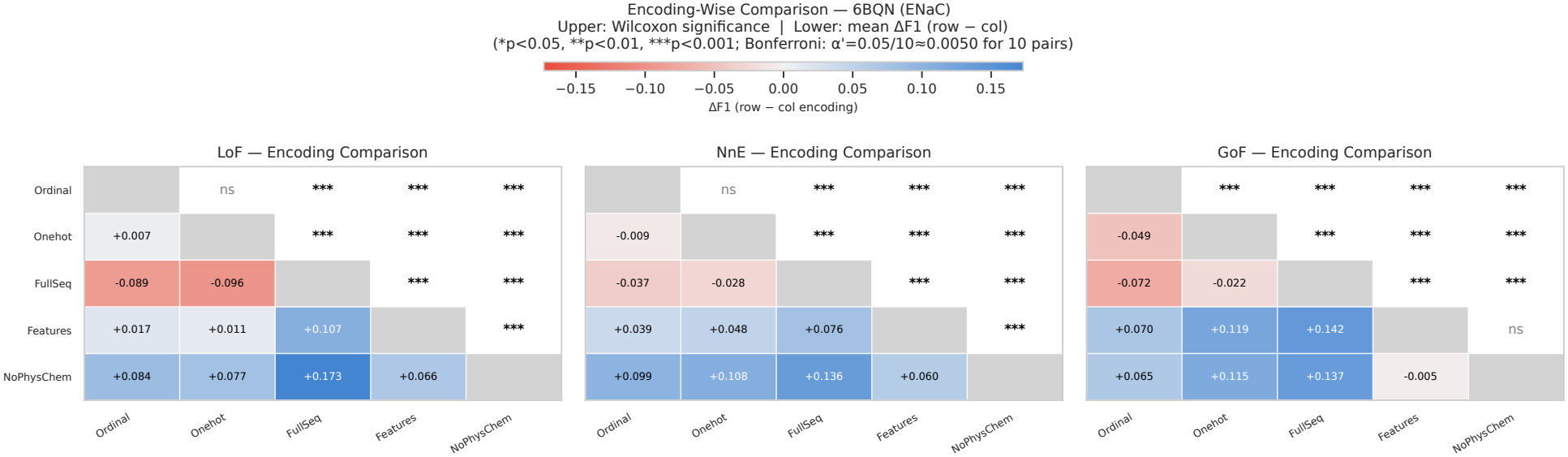
Comparing encodings F_1_ scores. Upper triangle contains Wilcoxon significance, lower triangle mean Δ*F*_1_ between rows and columns.

### Omitting Physicochemical Features Improves Best Configurations

As mentioned above, the RF with NoPhysChem model achieves a macro *F*_1_ of 0.545 ± 0.122 under mixed training, exceeding both the human-only (0.510 ± 0.125) and mouse-only (0.469) baselines (Table 2). The best-performing configurations across all three training conditions occurred when the 33 physicochemical descriptors were omitted from feature encoding (i.e., NoPhysChem). Similarly, the largest cross-species improvement (XGBoost with NoPhysChem: Δ = +0.112) uses this reduced feature set. This finding might look counterintuitive – removing information improves performance – but is consistent with the model-dependent effect of physicochemical features observed in the ablation study (see S1 Table). For tree-based models, the 33 physicochemical dimensions introduce noise that outweighs their signal, while the remaining 17 structural and sequential features capture the species-invariant biology sufficient for transfer. The NoPhysChem encoding achieved the highest Macro Δ*F*_1_ on the 6BQN (+0.112) and 6WTH (+0.124) templates, while performing comparably to the full features encoding on the hybrid 6WTH+6BQN template (+0.087 vs. +0.084). This suggests that the benefit of removing physicochemical features is most pronounced for single-structure templates (see S2 Table).

### Cross-Species Augmentation Helps the Sparsest Class

Having established that mouse data contains transferable signal under appropriate encodings and models, we now examine whether pooling mouse and human data (i.e., mixed training) improves prediction for each functional class individually. In Table 3 we computed the individual classes’ *F*_1_ scores for all models using the NoPhysChem encoding. It shows that the sparsest class LoF has a mean improvement of +0.05 when adding mouse data (mixed), with some models reaching +0.09 and only one model’s performance degrading (CatBoost). In general, adding mouse data can help any of the three classes, but the data’s impact depends on the model used.

**Table 3.**
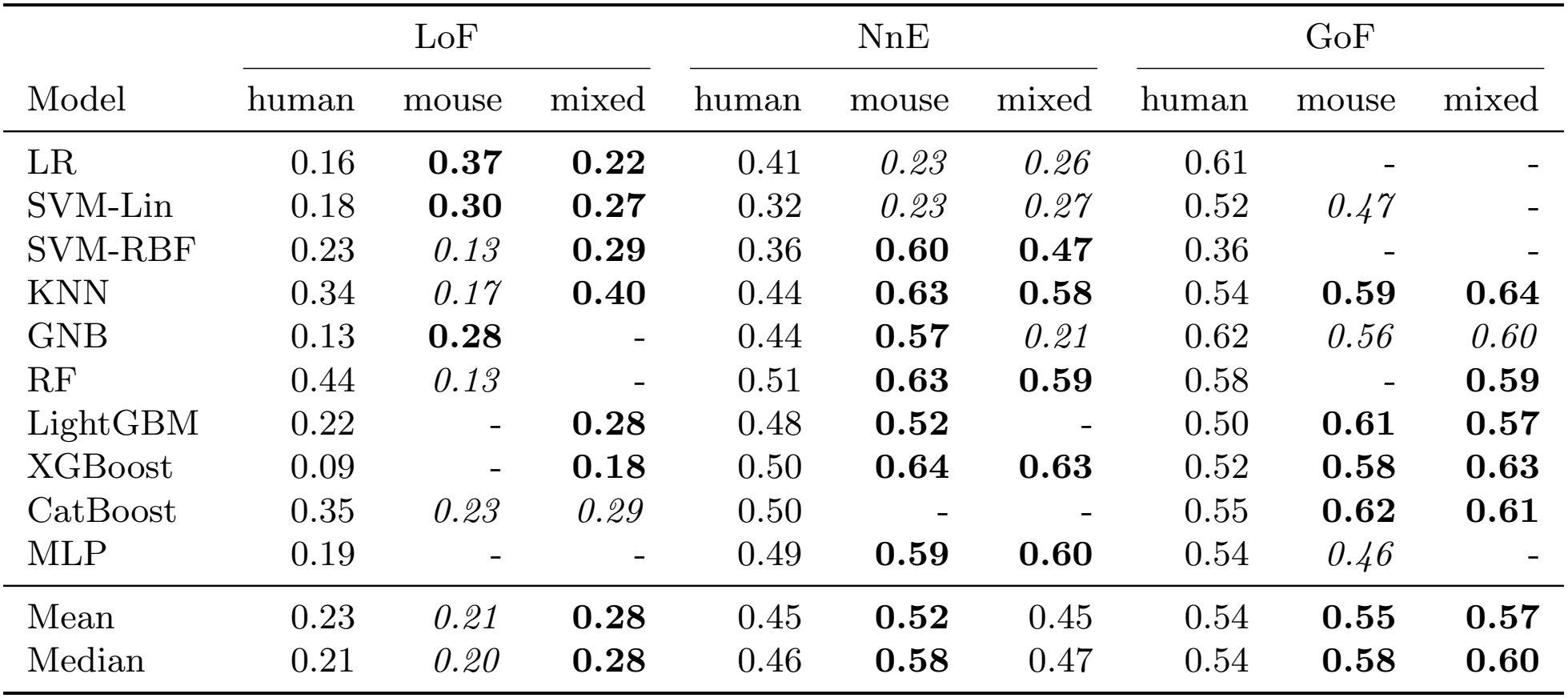
Per-class F_1_ for each model under human-only, mouse-only and mixed training with the NoPhysChem encoding. Values are seed- and fold-averaged. Mouse and mixed values are compared with human-only using a two-sided Wilcoxon signed-rank test on paired per-run differences (*α* = 0.05); significant improvements (mouse/mixed *>* human) are shown in bold, significant degradations are italicised, and non-significant differences are replaced by a dash (-). The *Mean* and *Median* rows and summarise each encoding column across all models.

|  | LoF |  |  | NnE |  |  | GoF |  |  |
| Model | human | mouse | mixed | human | mouse | mixed | human | mouse | mixed |
|---|---|---|---|---|---|---|---|---|---|
| LR | 0.16 | **0.37** | **0.22** | 0.41 | *0.23* | *0.26* | 0.61 | - | - |
| SVM-Lin | 0.18 | **0.30** | **0.27** | 0.32 | *0.23* | *0.27* | 0.52 | *0.47* | - |
| SVM-RBF | 0.23 | *0.13* | **0.29** | 0.36 | **0.60** | **0.47** | 0.36 | - | - |
| KNN | 0.34 | *0.17* | **0.40** | 0.44 | **0.63** | **0.58** | 0.54 | **0.59** | **0.64** |
| GNB | 0.13 | **0.28** | - | 0.44 | **0.57** | *0.21* | 0.62 | *0.56* | *0.60* |
| RF | 0.44 | *0.13* | - | 0.51 | **0.63** | **0.59** | 0.58 | - | **0.59** |
| LightGBM | 0.22 | - | **0.28** | 0.48 | **0.52** | - | 0.50 | **0.61** | **0.57** |
| XGBoost | 0.09 | - | **0.18** | 0.50 | **0.64** | **0.63** | 0.52 | **0.58** | **0.63** |
| CatBoost | 0.35 | *0.23* | *0.29* | 0.50 | - | - | 0.55 | **0.62** | **0.61** |
| MLP | 0.19 | - | - | 0.49 | **0.59** | **0.60** | 0.54 | *0.46* | - |
| Mean | 0.23 | *0.21* | **0.28** | 0.45 | **0.52** | 0.45 | 0.54 | **0.55** | **0.57** |
| Median | 0.21 | *0.20* | **0.28** | 0.46 | **0.58** | 0.47 | 0.54 | **0.58** | **0.60** |

Results for the other encodings are located in the Supplmentary Information’s S4 Table, S5 Table, S6 Table and S7 Table. The three largest per-class improvements under mixed training are LR with Onehot encoding for LoF (Δ = +0.250), KNN with NoPhysChem encoding for NnE (Δ = +0.143), and LR with Onehot encoding for GoF (Δ = +0.316), the largest class-specific delta overall. However, this extreme per-class gain in LR with Onehot corresponds to a severe failure mode on neutral variants, where NnE *F*_1_ collapses from 0.432 to 0.064 (Δ = −0.368), reflecting an uncalibrated shift in decision threshold rather than balanced functional discrimination.

Across all 50 model-encoding configurations, the mean change in macro *F*_1_ is +0.016 (32/50 positive), indicating no systematic improvement at the aggregate level. This is expected: the macro *F*_1_ averages three classes with very different baseline difficulties and sample sizes (LoF: 15 human variants, NnE: 26, GoF: 30).

A large improvement in the class (LoF) with the sparsest data can therefore be cancelled by a small degradation in an easier class (GoF), masking the class-specific benefit. The per-class analysis reveals a different picture: the best three models’ *F*_1_ scores are consistently improved when adding mouse data (see Figure 3). The significance pattern in Figure 3 matches Table 3 exactly: KNN achieves statistically significant gains across all three classes (*p <* 0.05), whereas SVM-RBF shows significant improvements in LoF and NnE with GoF remaining unchanged.

**Fig 3.**
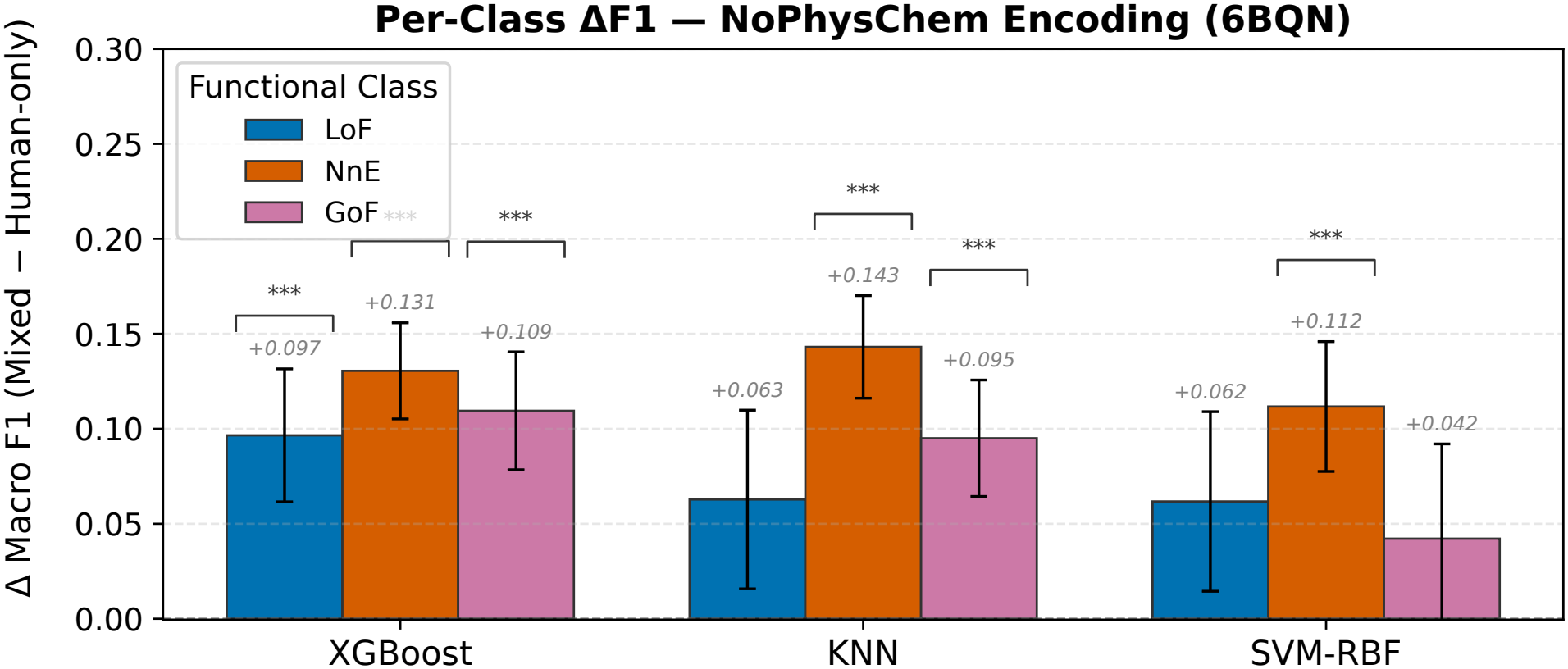
Change in per-class *F*_1_ when switching from human-only to mixed training 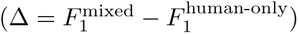 for XGBoost, KNN and SVM-RBF models with the NoPhysChem encoding. Significance levels: *** p *<* 0.001, ** p *<* 0.01, * p *<* 0.05 (paired Wilcoxon, n=10). Error bars show standard error of the mean.

#### Per-class precision-recall

The sparsest class is LoF (15 of 71 human variants, 21.1%; see Table 1), and it is the class that benefits most from cross-species augmentation. To separate changes in recall from changes in precision, Figure 4 shows significant improvements and degradations in the precision-recall plane; all three conditions are evaluated on the same human holdout, so a model that moves right gains recall and a point that moves up gains precision. For LoF, mouse-only training does not show a clear trend, although most *F*_1_ gain can be attributed to a gain in recall. The mixed training improves recall for several models, with the best model, KNN, improving in both directions. For NnE, mouse-only training improves only the recall, while mixed training improves most models in both directions. GoF, the largest human class, is comparatively stable across conditions, but adding mouse data improves the models towards higher precision. Human variants are predominantly GoF (42.25%), whereas the mouse ENaC variant is predominantly NnE (49.78%; Table 1). This cross-species class-prior shift explains why mouse-only models exhibit high recall but lower precision for NnE, and why mixed training - which rebalances the combined prior - recalibrates this behaviour.

**Fig 4.**
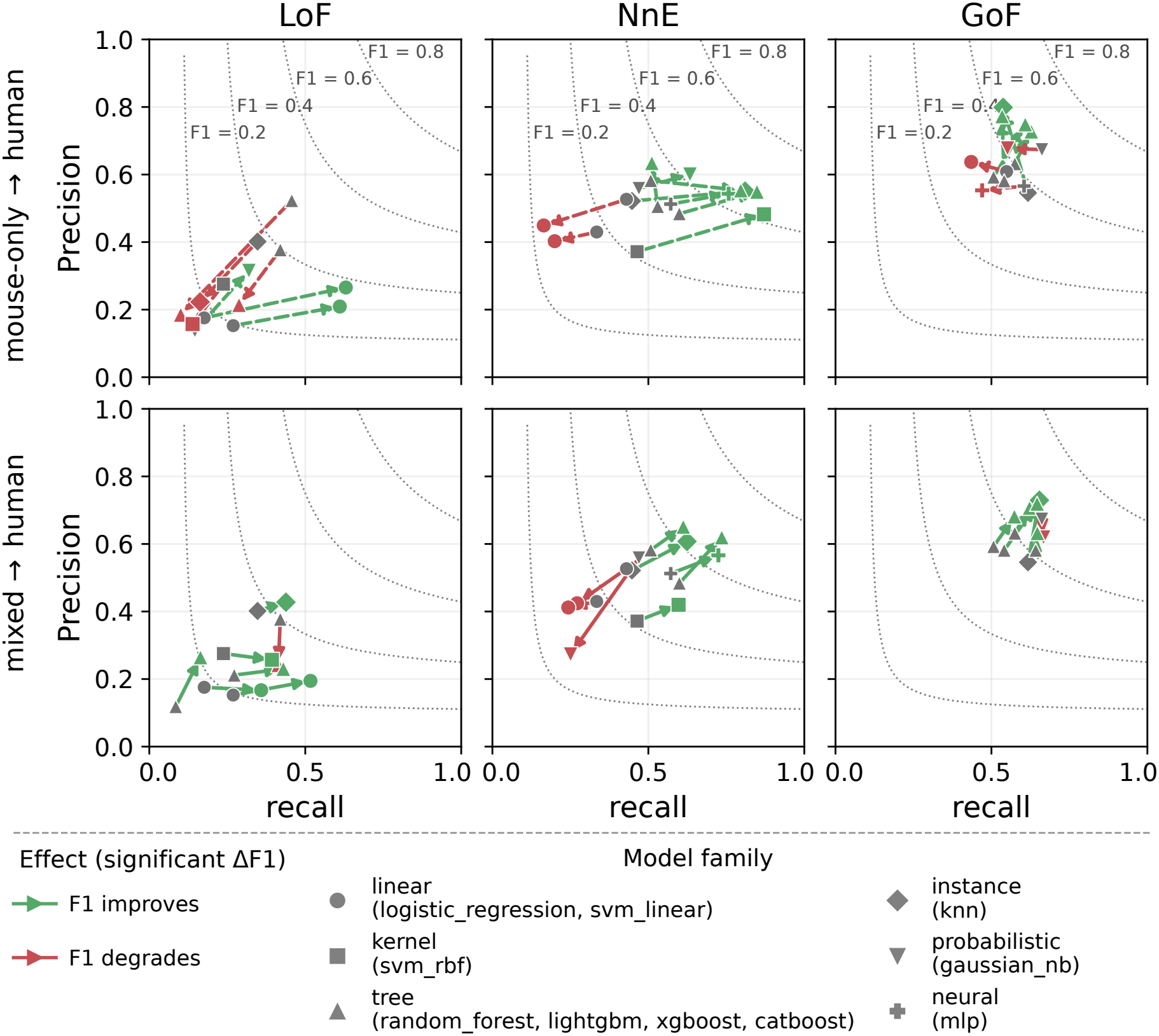
Significant improvements and degradations for LoF, NnE and GoF precision-recall by model and training condition, evaluated on the same human holdout.

### Structure-Dependent Encoding Sensitivity

The choice of protein template structure modulated the effectiveness of feature-based encodings (Figure 5 and S2 Table). Figure 6 (A) shows how many of the residues are resolved for each structure. The hybrid 6WTH+6BQN template yielded the highest NnE gain (Δ*F*_1_ = +0.122) using the feature encoding, compared to a modest +0.059 on 6BQN and a degradation of −0.060 on 6WTH alone. This aligns with expectations since 6WTH represents only the extracellular domain. Conversely, the GoF class benefited most from the 6BQN template (Δ*F*_1_ = +0.077), while the LoF class saw the largest gain on 6WTH (Δ*F*_1_ = +0.205). This suggests that structural feature quality varies across templates, with the hybrid model providing more informative representations for the NnE class. However, it is worth noting that in the case of Liddle syndrome (GoF), the prominent mutations are frameshifts or deletions in the intracellular C-termini, which are not resolved in any of the available structures. Since our dataset only included missense variants, the GoF class benefits from this 6BQN template.

**Fig 5.**
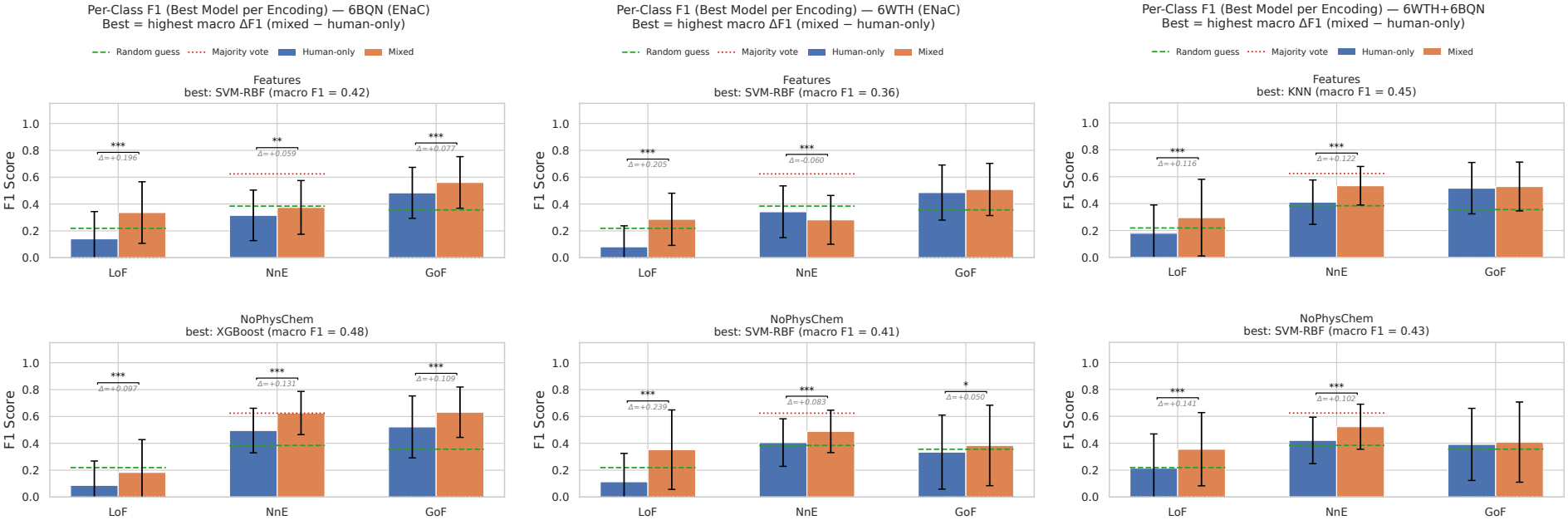
Per-class *F*_1_ scores for the best model per encoding, comparing human-only (blue) and mixed (orange) training conditions across features and NoPhysChem encodings, for the 6BQN (left), 6WTH (center), and hybrid 6WTH+6BQN (right) templates. The best model is selected by highest Macro Δ*F*_1_ (mixed − human-only). Significance brackets indicate paired Wilcoxon signed-rank test (*α* = 0.05).

**Fig 6.**
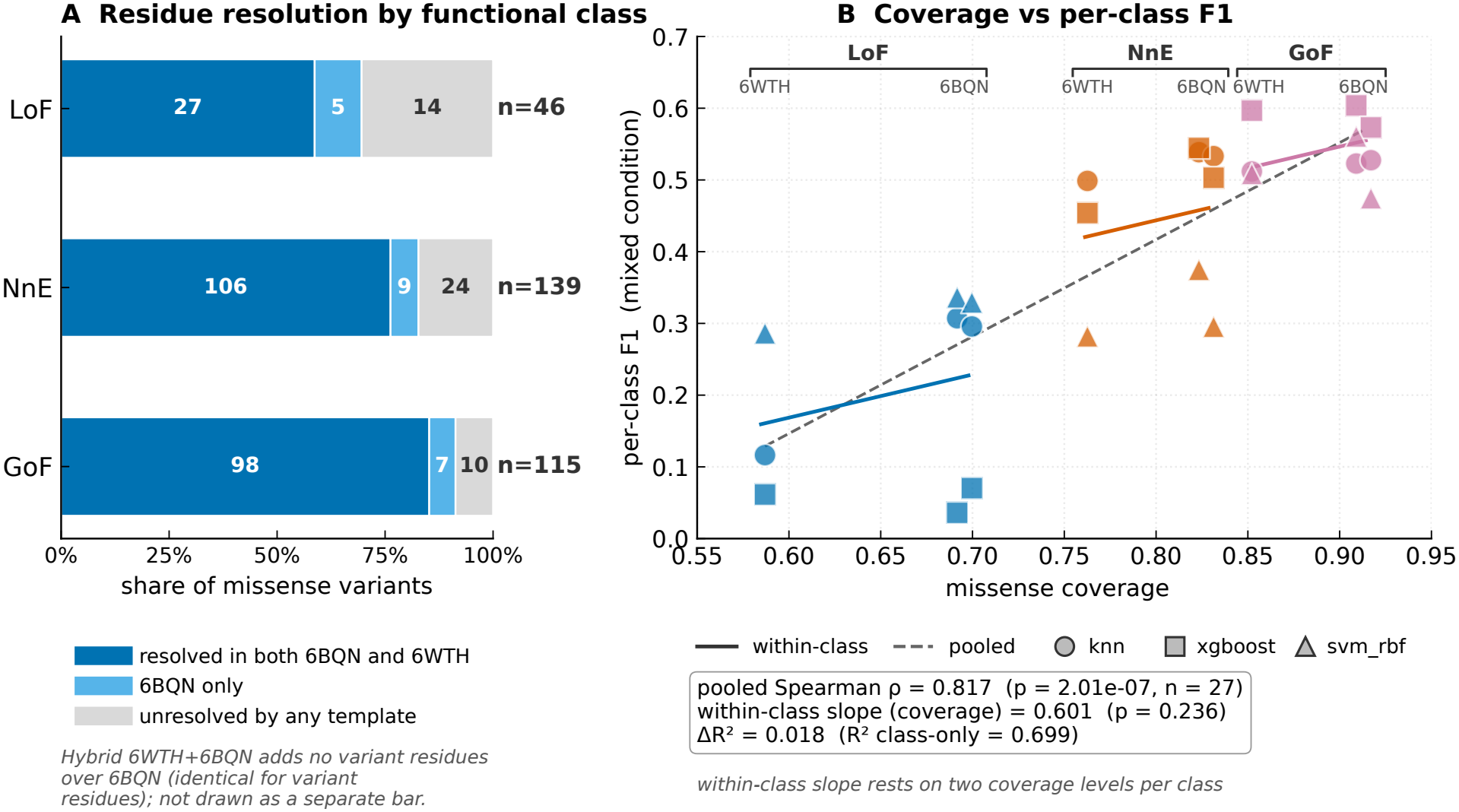
Residue-level coverage of missense variants and its relationship to per-class F1. (A) Share of variants per functional class whose residue is resolved in both 6BQN and 6WTH, in 6BQN only, or in neither template; the hybrid 6WTH+6BQN adds no variant residues over 6BQN. (B) Per-class F1 (mixed training, Features encoding, top-3 architectures) versus missense coverage. The pooled fit (dashed) is strongly positive (Spearman *ρ* = 0.82), but class fixed effects absorb most of this variation (*R*^2^ = 0.70): the within-class slope is small and non-significant (Δ*R*^2^ = 0.02, *p* = 0.24), indicating that the apparent coverage effect is largely confounded with class size and intrinsic difficulty.

Figure 6 (B) shows that the per-class F1 score depends mostly on the number of samples of a class, not so much on the number of resolved missense locations. The within-class slope is not significant.

## Discussion

The primary finding of this study is that cross-species augmentation produces a small but statistically significant aggregate macro *F*_1_ improvement in four of five encodings. The overall +0.016 mean and 32/50 positive configurations therefore describe a real but modest positive shift (see Table 2). The benefit is concentrated in the sparsest class, LoF (see Table 1), while NnE is the exception: although the mouse-only models outperform human-only models, the mixed models show no significant change. This aggregated figure understates the effect at the level of individual models: cross-species augmentation yields statistically significant gains for specific model–encoding configurations in four of the five encodings, and these gains are obscured by global macro-averaging because absolute improvements in the data-starved LoF class are numerically diluted by the much larger, high-baseline GoF and NnE classes.

This class-specific benefit is consistent with the broader VEP literature: LoF is systematically more difficult to predict than GoF across diverse protein families [7, 90]. Augmentation strategies that provide additional examples of the minority classes can partially close this gap. Beyond the specific ENaC results, the species-transfer cross-validation protocol – with shared human test folds across human-only, mouse-only, and mixed training – is a reusable evaluation framework for any channelopathy with orthologous model-organism data.

Evidence from the precision-recall plane (Figure 4) clarifies where this benefit comes from. For LoF, mixed training moves several models up and to the right, improving both precision and recall. In contrast, mouse-only training for NnE shifts the performance exclusively to the right (indicating higher recall without improved precision), consistent with a training-prior effect rather than improved NnE discrimination. GoF, the largest human class, shows modest improved performance when mouse data are incorporated into certain models.

The NnE exception has a mechanistic explanation. The two species are almost perfectly separable in the feature space: linear models trained to predict the species label from the same NoPhysChem features reach 100% cross-validated accuracy when the two species-indicator features are present, and still 83.8% (LR) and 89.2% (RF) when they are removed. The features that drive this separation are the same structural and evolutionary features that carry the NnE signal (i.e., relative solvent accessibility, C*β* density, aligned position, B-factor, and BLOSUM score). A pooled model can therefore satisfy the training objective by partitioning the input space by species rather than learning a shared NnE concept. Because these features are biologically meaningful, we retain the species indicators and the biological features and report their ablation ( S1 Table and S1 Fig) rather than removing them.

### Model and Encoding Implications

Three models capture complementary strengths (Tables 2 and 3), all with NoPhysChem encoding - RF, XGBoost, and KNN. As such, RF achieves the best mixed-training macro *F*_1_ (0.545). XGBoost shows the largest macro-*F*_1_ improvement from cross-species augmentation (Δ =+0.112). KNN yields the largest NnE gain (Δ = +0.143); however, this improvement represents a model-specific exception rather than evidence of systematic benefit for the class. Consequently, model choice should be guided by the goal: RF for overall mixed-training performance, XGBoost for maximizing the cross-species improvement signal, and KNN for NnE-specific gains. The largest per-class gains from mixed training - LR with Onehot for LoF (+0.250) and GoF (+0.316) - should be interpreted with caution: they coincide with a collapse of neutral-variant discrimination, in which NnE *F*_1_ falls from 0.432 to 0.064 (Δ = −0.368), consistent with an uncalibrated decision-threshold shift rather than balanced functional discrimination.

### Feature Engineering Encodes Transferable Biology

Cross-species transfer is encoding-dependent: engineered features such as hydrophobicity change, solvent accessibility, and secondary structure context are likely conserved between human and mouse ENaC orthologs, whereas sequence-based encodings implicitly encode species-specific residue identities that hamper transfer. The leave-one-group-out ablation (S1 Table) corroborates this: the effect of removing structural features (RSA, C*_β_* density, B-factor) is condition-dependent. Performance decline by a mean of -4.5% (human-only, 9/10 models affected), -3.9% (mixed, 8/10 models), and -1.2% (mouse-only, 6/10 models). The minimal degradation observed in the mouse-only condition likely stems from the structural features being derived from a human cryo-EM structure, which offers reduced transferability when applied exclusively to mouse data.

### Physicochemical Feature Contributions Are Model-Dependent

Unlike structural features, the effect of physicochemical features varies substantially across model families (S1 Table). Removing them improves the best-performing tree-based and instance-based models (RF: +15.2%, KNN: +17.1%) but degrades linear and probabilistic models (LR: −18.1%, GNB: −18.3%, SVM-linear: −15.4%). This model-family split reflects a curse-of-dimensionality effect in a small dataset: with *N* = 281 mixed-training samples, removing the 33 physicochemical properties lowers the feature-to-sample ratio from ≈ 1:6 to ≈ 1:17. The reduced ratio mitigates the sparsity of distance calculations for KNN and prevents split degradation caused by uninformative variables in RF and XGBoost, whereas linear models still rely on these continuous dimensions to establish a planar separation.

The NoPhysChem encoding is best or comparable across templates (S2 Table). It achieves the highest macro Δ*F*_1_ on 6BQN (+0.112) and 6WTH (+0.124). NoPhysChem is equally competitive (+0.084) to the full Features encoding on 6WTH+6BQN (+0.087). On the hybrid template the Features encoding (+0.122) wins the NnE class from NoPhysChem (+0.102). The clearest advantage of NoPhysChem is therefore on single-structure templates, suggesting that structural and sequential features alone capture the most transferable biological information for cross-species VEP. Feature-based encoding performance does not vary significantly across the three protein template structure (6BQN vs. 6WTH vs. 6WTH+6BQN). The hybrid 6WTH+6BQN model, which combines the broader-coverage 6BQN core with the higher-resolution 6WTH extracellular regions, provided the most transferable structural features for NnE classification.

### Practical Significance

To contextualise the magnitude of the observed improvements, we compare the best mixed-training results against the two baselines (Table 4). The best mixed-training configuration (RF with NoPhysChem encoding) achieves a macro *F*_1_ of 0.545 ± 0.122, compared to the random baseline of 0.330 and the majority-class baseline of 0.197. The per-class improvements – LoF +0.250, NnE +0.143, GoF +0.316 – are best-case values across all encodings rather than the single best mixed configuration, but they represent meaningful gains relative to these baselines, particularly for the minority LoF class. However, with a best absolute macro *F*_1_ of 0.545, performance remains substantially below the threshold for clinical deployment. These models are best understood as a statistically significant improvement over uninformed baselines, not as clinically actionable predictors.

**Table 4.** Top five model–encoding combinations by macro F_1_ for mixed training, plus the best human-only model (RF with NoPhysChem). Evaluated on human test folds. Δ = mixed − human-only. Baselines: random = 0.33, majority = 0.197. The *Mean* row averages across all 50 model–encoding configurations.

| **Model** | **Encoding** | **Human-only** | **Mouse-only** | **Mixed** | **Δ** |
|---|---|---|---|---|---|
| RF | NoPhysChem | **0.510** | 0.446 | **0.545** | +0.035 |
| KNN | NoPhysChem | 0.440 | 0.463 | 0.541 | +0.100 |
| XGBoost | NoPhysChem | 0.368 | 0.445 | 0.480 | **+0.112** |
| KNN | Features | 0.358 | **0.467** | 0.456 | +0.099 |
| MLP | NoPhysChem | 0.407 | 0.403 | 0.454 | +0.047 |
| *Largest* Δ *(mixed vs. human-only):* |  |  |  |  |  |
| XGBoost | NoPhysChem | 0.368 | 0.445 | 0.480 | **+0.112** |
| SVM-RBF | Features | 0.313 | 0.382 | 0.424 | +0.111 |
| KNN | NoPhysChem | 0.440 | 0.463 | 0.541 | +0.100 |
| **Mean** | **(all 50)** | 0.342 | 0.338 | 0.359 | +0.016 |
| **Median** | **(all 50)** | 0.339 | 0.348 | 0.348 | +0.010 |

### Open Questions

Two methodological questions warrant further investigation. First, the positional mapping between mouse and human ENaC relies on a multiple sequence alignment, which introduces uncertainty at poorly conserved positions. Alignment errors could attenuate the transfer signal, particularly in loop regions where sequence conservation is lower. Second, naturally occurring sequence differences between orthologous ENaC subunits could themselves serve as a source of NnE training examples, under the assumption that inter-species substitutions at positions conserved within each species are functionally neutral. This would enlarge the smallest class without requiring new electrophysiological experiments. More broadly, orthologous wild-type subunits differ slightly in amino acid sequence; assuming that closely related species of similar environment and physiology function equivalently, this inter-species variation could itself provide a source of general no-net-effect examples.

### Future Directions

The findings also motivate several directions for future work. Extending the dataset to additional species beyond mouse would test whether further augmentation continues to benefit underrepresented classes, and would help address the need for larger, more diverse training data that currently keeps absolute performance below clinically actionable levels. Incorporating further feature encodings – particularly protein language model embeddings such as ESM [91] – may capture evolutionary information that complements the engineered features, while comparison with general-purpose variant effect predictors such as AlphaMissense [92] would contextualise our specialised model against state-of-the-art methods. Because the model-dependent effect of physicochemical features warrants systematic investigation into which specific properties are most informative for transmembrane proteins, and because the best-performing techniques here may not generalise to other datasets, we recommend evaluating an ablated feature set across a diverse range of models when applying this framework elsewhere. Finally, whether similarity-based or deep-learning models with learned latent representations can outperform the gradient-boosted trees that gave the largest aggregate improvement remains an open question.

### Limitations

Several limitations should be noted. First, all structural features were derived from cryo-EM-derived structures of human ENaC (6BQN hybrid), and residues not resolved in these structures were flagged but necessarily lack structural context. The ENaC structures are incomplete (e.g. pore-region, intracellular N- and C-termini and parts of the extracellular domains are not sufficiently resolved), no open structure exists, neither does a structure for mouse ENaC. This brings limitations in the feature set. Second, the dataset of 296 variants, while the largest available for ENaC, remains small by modern machine-learning standards and is limited to missense substitutions. Third, the improvement from cross-species augmentation is concentrated in LoF, with NnE the exception – a finding that underscores the importance of disaggregated evaluation metrics in VEP research. Finally, 60 variants (≈ 20%) reside in intrinsically disordered terminal regions that lack cryo-EM coordinates and therefore receive pseudo-resolved sentinel values for the structural features. This allows models to separate core from terminal variants, but it limits residue-specific structural transferability in the tail regions.

## Conclusion

Cross-species data augmentation can improve class-specific variant effect prediction for human ENaC: pooling mouse and human missense data produced small but statistically significant, encoding- and class-dependent gains that were concentrated in the data-starved loss-of-function class and were masked by aggregate macro-averaging. The strongest mixed-training configurations relied on a reduced feature set that omitted physicochemical descriptors. These findings establish cross-species augmentation as a viable strategy for mitigating data scarcity in variant effect prediction when human experimental data remain limited.

## Supporting information

### Acknowledgement

This work was funded by the Deutsche Forschungsgemeinschaft, Forschungsimpuls CytoTransport, (DFG, German Research Foundation) project ID 528562393-FIP 26. All calculations were performed on the high-performance computing cluster of the Bonn-Rhein-Sieg University of Applied Sciences (BRSU), Sankt Augustin, Germany. BRSU’s computer hardware was partially supported by the Federal Ministry for Education and Research, and by the Ministry for Innovation, Science, Research, and Technology of the state North Rhine-Westphalia (research grant 13FH156IN6). The authors thank Rudolf Berrendorf and Javed Razzaq for their continuous development and support of our high performance cluster.

## Credit

Conceptualization: A.H., M.A., K.N.K.; Data curation: A.H., N.P., K.L.L.L., M.A.; Formal analysis: A.H.; Funding acquisition: M.A., K.N.K.; Investigation: A.H., N.P., K.L.L.L.; Methodology: A.H., N.P., K.N.K.; Project administration: K.N.K.; Resources: M.A., K.N.K.; Software: A.H., N.P.; Supervision: M.A., K.N.K.; Validation: A.H., N.P., K.L.L.L.; Visualization: A.H.; Writing – original draft: A.H., K.N.K.; Writing – review & editing: A.H., K.L.L.L., M.A., K.N.K.

## Feature Ablation Study

To quantify the contribution of each feature category, we performed a leave-one-group-out ablation study [1] across all ten models under the same species-transfer CV protocol. The 50 features were partitioned into three groups – physicochemical (33), structural (8), and sequential/evolutionary (9) – and each group was removed in turn while retaining the remaining features. Table S1 and Figure S1 summarise both the absolute macro *F*_1_ and the relative change upon group removal. Be aware that all models were retrained, so the macro *F*_1_ scores are not the same as in the previous experiments.

**S1 Table.** Leave-one-group-out feature ablation for the feature encoding. Values are macro F_1_; Δ% is the relative change when each of the three feature groups (physicochemical, structural, sequential/evolutionary) is removed. Results are averaged across all three training conditions (human-only, mouse-only, mixed).

|  | Full | −Physchem | Δ% | −Struct | Δ% | −Seq | Δ% |
|---|---|---|---|---|---|---|---|
| LR | 0.438 | 0.359 | −18.1 | 0.445 | 1.6 | 0.435 | −0.7 |
| SVM-Lin | 0.420 | 0.356 | −15.4 | 0.400 | −4.7 | 0.418 | −0.5 |
| SVM-RBF | 0.419 | 0.430 | 2.5 | 0.396 | −5.6 | 0.426 | 1.7 |
| KNN | 0.389 | 0.456 | 17.1 | 0.385 | −1.1 | 0.375 | −3.5 |
| GNB | 0.438 | 0.357 | −18.3 | 0.423 | −3.3 | 0.427 | −2.4 |
| RF | 0.414 | 0.477 | 15.2 | 0.392 | −5.3 | 0.409 | −1.2 |
| LightGBM | 0.431 | 0.441 | 2.3 | 0.426 | −1.2 | 0.421 | −2.4 |
| XGBoost | 0.414 | 0.421 | 1.7 | 0.405 | −2.1 | 0.409 | −1.0 |
| CatBoost | 0.435 | 0.439 | 0.9 | 0.409 | −5.9 | 0.435 | 0.1 |
| MLP | 0.375 | 0.403 | 7.5 | 0.358 | −4.6 | 0.386 | 2.8 |
| Mean | 0.417 | 0.414 | −0.8 | 0.404 | −3.2 | 0.414 | −0.7 |

**S1 Fig.**
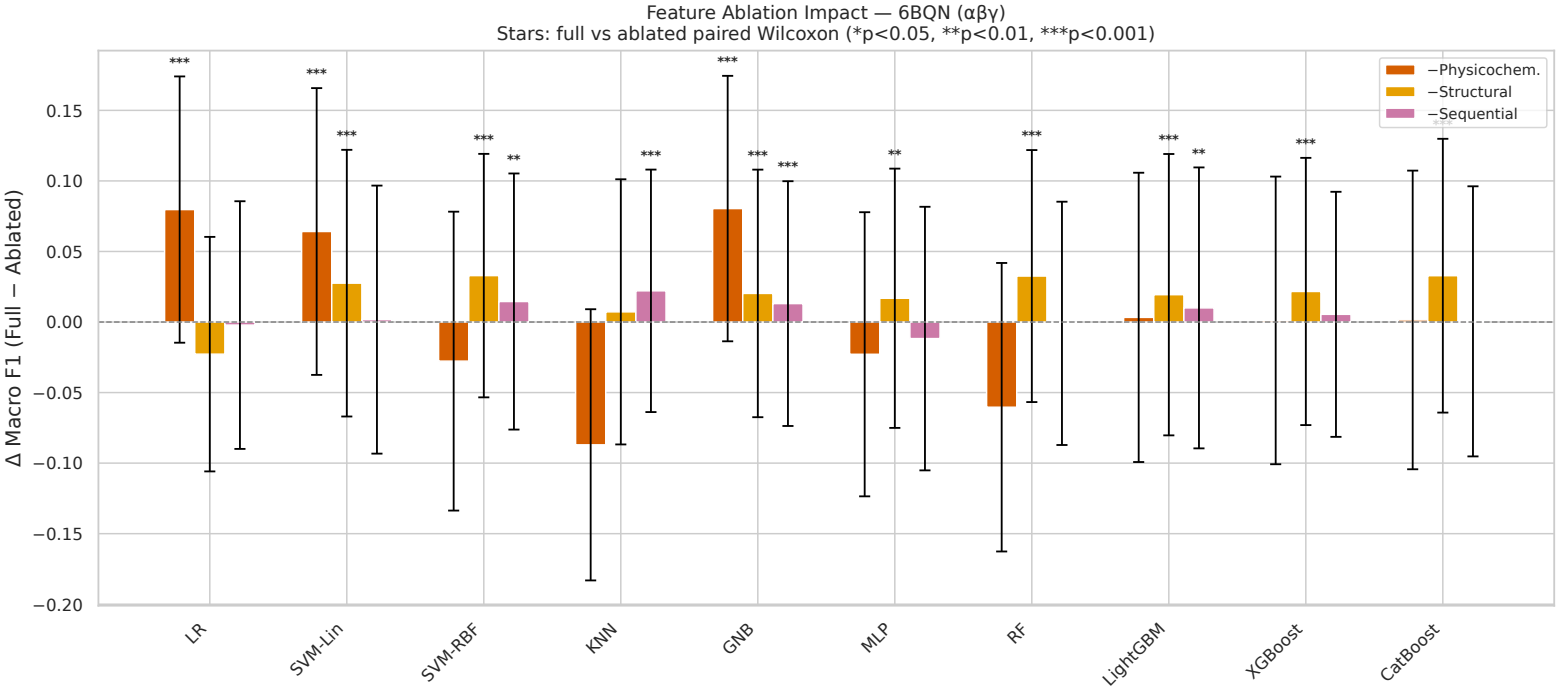
Relative change in macro F_1_ when each feature group is removed from the feature encoding (leave-one-group-out ablation). Panels show results per training condition; the rightmost panel summarises the mean ± standard error of the mean (SEM) across all ten models. Negative values indicate performance degradation upon feature removal.

### Removing Physicochemical Features Improves the Best Configurations

The headline finding of the ablation is that removing the 33 physicochemical descriptors improves the strongest model configurations. The best reduced-feature result is RF at 0.477, averaged across all training conditions (+15.2% relative improvement). This is consistent with the main-text result that the NoPhysChem encoding – structural and sequential/evolutionary features only – achieves the best mixed macro *F*_1_ (0.545 *±* 0.122 for RF).

Removing structural features (RSA, B-factor, DSSP, C*_β_* density) produces a condition-dependent effect, with mean relative Δ values of -4.5% (human-only), -3.9% (mixed), and -1.2% (mouse-only). The effect is strongest in the human-only condition, where 9 of 10 models degrade, but weaker in the mixed condition (8 of 10) and inconsistent in the mouse-only condition (6 of 10, with several models improving). Since RSA and contact density are computed from the shared human cryo-EM-derived structure (6BQN), they are equally informative for both species, yet the structural features appear most beneficial when only human data is available.

### Physicochemical Feature Removal Has Model-Dependent Effects

Removing the 33 physicochemical features reveals a clear split between model families. Linear models (LR: *−*19.8 %, SVM-linear: *−*15.3 %) and Gaussian Naïve Bayes (*−*20.2 %) degrade substantially under mixed training, indicating that these models extract genuine signal from the physicochemical descriptors – hydrophobicity, polarity, volume, and charge are biophysically meaningful and linearly correlated with functional effects. In contrast, more flexible models improve when these features are removed: distance-based KNN (+7.4%), tree-based RF (+11.0%), and neural-network MLP all benefit, suggesting that for these model families the noise introduced by the 33 physicochemical dimensions outweighs their signal, particularly given the limited sample size of 296 variants. The overall mean change is -3.0% (mixed training), but this aggregate masks the opposing directions. Under mouse-only training, the effect is reversed: most models improve when physicochemical features are removed (mean +1.4%), suggesting that the physicochemical features provide less compensatory signal in the mouse-only regime than previously assumed. These results indicate that the impact of physicochemical features is model-dependent: flexible models with built-in feature selection or distance-based aggregation can ignore noisy dimensions, while linear models are more susceptible to the increased dimensionality.

### Sequential/Evolutionary Features Contribute Moderately

Removing the nine sequential/evolutionary features (BLOSUM62, position, species and subunit indicators) has a moderate and condition-dependent mean effect (-1.2% human-only, -0.5% mixed, -0.4% mouse-only). The effect is model-dependent: SVM-Lin improves by -0.6% in the mixed condition, while GNB drops by -2.1%, suggesting that the impact of these features varies with model capacity. However, the magnitudes are small and no model degrades by more than 5.7% in the mixed condition, indicating that sequential/evolutionary features are the least impactful group overall.

### Reduced Feature Set: A Nuanced Recommendation

The improvement from removing physicochemical features is not universal: the reduction benefits only 2 of 10 models under mixed training (RF and KNN), while 5 degrade and 3 remain unchanged. We therefore recommend the NoPhysChem encoding (structural + sequential features only) for the best-performing configurations, while noting that the full 50-feature set yields better average performance across all models. The choice should be guided by whether the goal is maximising top-end performance (NoPhysChem) or maintaining robustness across diverse model families (full set).

## Encoding Comparison Across Protein Templates

A comprehensive comparison of all five encodings across the three protein templates, showing per-class *F*_1_ scores and Δ*F*_1_ for the best model per configuration (Table S2).

**S2 Table.** Species-transfer performance (human test set) for the best model per encoding, comparing the four main encodings against the Features encoding without physicochemical features (*NoPhysChem*). For each (structure, encoding) pair the best model is selected by macro Δ*F*_1_ (mixed − human-only). Per-class *F*_1_ scores are shown for the human-only 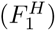 and mixed 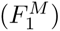 training conditions, together with their difference Δ. The largest Δ per class within each structure block is shown in **bold**.

|  |  |  | LoF |  |  | NnE |  |  | GoF |  |  |  |
| Structure | Encoding | Model | *F*<sub>1</sub><sup>*H*</sup> | *F*<sub>1</sub><sup>*M*</sup> | Δ | *F*<sub>1</sub><sup>*H*</sup> | *F*<sub>1</sub><sup>*M*</sup> | Δ | *F*<sub>1</sub><sup>*H*</sup> | *F*<sub>1</sub><sup>*M*</sup> | Δ | Macro Δ |
|---|---|---|---|---|---|---|---|---|---|---|---|---|
| 6BQN | Ordinal | SVM-Lin | 0.162 | 0.205 | 0.043 | 0.255 | 0.300 | 0.045 | 0.357 | 0.480 | 0.123 | 0.070 |
|  | Onehot | LR | 0.039 | 0.289 | **0.250** | 0.432 | 0.064 | -0.368 | 0.127 | 0.443 | **0.316** | 0.066 |
|  | FullSeq | LightGBM | 0.052 | 0.120 | 0.067 | 0.325 | 0.308 | -0.017 | 0.364 | 0.488 | 0.124 | 0.058 |
|  | Features | SVM-RBF | 0.141 | 0.336 | 0.196 | 0.316 | 0.375 | 0.059 | 0.483 | 0.561 | 0.077 | 0.111 |
|  | NoPhysChem | XGBoost | 0.087 | 0.183 | 0.097 | 0.495 | 0.626 | **0.131** | 0.522 | 0.632 | 0.109 | **0.112** |
| 6WTH | Ordinal | SVM-Lin | 0.155 | 0.213 | 0.058 | 0.270 | 0.299 | 0.029 | 0.372 | 0.484 | 0.112 | 0.066 |
|  | Onehot | LR | 0.040 | 0.289 | **0.249** | 0.431 | 0.064 | -0.367 | 0.125 | 0.439 | **0.314** | 0.065 |
|  | FullSeq | LightGBM | 0.060 | 0.136 | 0.076 | 0.324 | 0.313 | -0.011 | 0.377 | 0.499 | 0.121 | 0.062 |
|  | Features | SVM-RBF | 0.081 | 0.286 | 0.205 | 0.342 | 0.282 | -0.060 | 0.485 | 0.508 | 0.023 | 0.056 |
|  | NoPhysChem | SVM-RBF | 0.114 | 0.353 | 0.239 | 0.406 | 0.489 | **0.083** | 0.335 | 0.384 | 0.050 | **0.124** |
| 6WTH+6BQN | Ordinal | SVM-Lin | 0.166 | 0.227 | 0.061 | 0.232 | 0.314 | 0.082 | 0.386 | 0.478 | 0.092 | 0.078 |
|  | Onehot | LR | 0.049 | 0.289 | **0.240** | 0.422 | 0.064 | -0.358 | 0.121 | 0.438 | **0.317** | 0.066 |
|  | FullSeq | LightGBM | 0.065 | 0.153 | 0.088 | 0.323 | 0.313 | -0.010 | 0.361 | 0.480 | 0.119 | 0.065 |
|  | Features | KNN | 0.180 | 0.296 | 0.116 | 0.411 | 0.533 | **0.122** | 0.515 | 0.528 | 0.013 | 0.084 |
|  | NoPhysChem | SVM-RBF | 0.215 | 0.355 | 0.141 | 0.421 | 0.523 | 0.102 | 0.391 | 0.408 | 0.017 | **0.087** |

## Comparison of Protein Structures

We compared the species transfer effect between all structures in Figure S2 and found no significant differences. This null result is informative: it demonstrates that the transfer effect is robust to the choice of human ENaC structure, relieving a practical dependency on a specific cryo-EM-derived conformation.

**S2 Fig.**
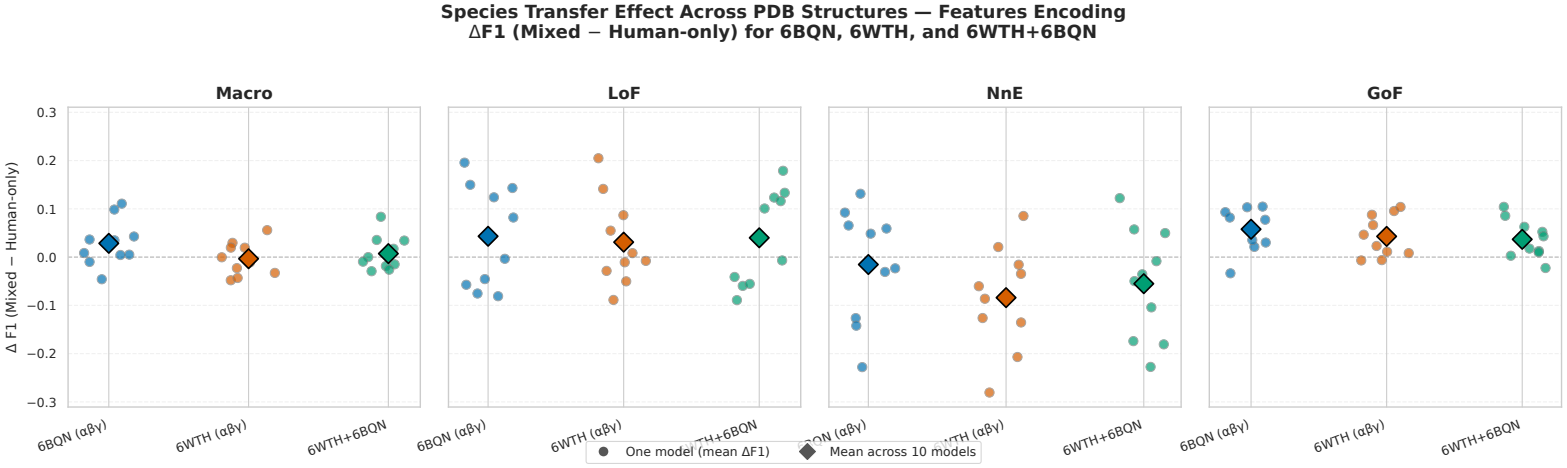
Species transfer effect across PDB structures. No significant difference was uncovered.

## Full Results

**S3 Table.** Complete macro F_1_ scores for all 40 model–encoding combinations across three training conditions.

| **Model** | **Encoding** | **Human-only** | **Mouse-only** | **Mixed** |
|---|---|---|---|---|
| LR | Ordinal | 0.265±0.084 | 0.365±0.120 | 0.309±0.122 |
| LR | Onehot | 0.199±0.065 | 0.351±0.107 | 0.265±0.080 |
| LR | FullSeq | 0.283±0.103 | 0.315±0.123 | 0.322±0.120 |
| LR | Features | 0.383±0.113 | 0.360±0.103 | 0.337±0.101 |
| LR | NoPhysChem | 0.393±0.134 | 0.402±0.103 | 0.364±0.108 |
| SVM-Lin | Ordinal | 0.258±0.123 | 0.363±0.135 | 0.328±0.130 |
| SVM-Lin | Onehot | 0.286±0.116 | 0.308±0.119 | 0.267±0.115 |
| SVM-Lin | FullSeq | 0.277±0.106 | 0.231±0.102 | 0.313±0.135 |
| SVM-Lin | Features | 0.323±0.113 | 0.379±0.124 | 0.365±0.127 |
| SVM-Lin | NoPhysChem | 0.341±0.130 | 0.335±0.129 | 0.354±0.133 |
| SVM-RBF | Ordinal | 0.416±0.154 | 0.219±0.078 | 0.341±0.151 |
| SVM-RBF | Onehot | 0.356±0.126 | 0.209±0.068 | 0.336±0.129 |
| SVM-RBF | FullSeq | 0.302±0.103 | 0.179±0.011 | 0.316±0.098 |
| SVM-RBF | Features | 0.313±0.113 | 0.382±0.149 | 0.424±0.130 |
| SVM-RBF | NoPhysChem | 0.317±0.146 | 0.374±0.186 | 0.389±0.172 |
| KNN | Ordinal | 0.448±0.149 | 0.411±0.178 | 0.425±0.164 |
| KNN | Onehot | 0.485±0.120 | 0.434±0.177 | 0.452±0.168 |
| KNN | FullSeq | 0.314±0.136 | 0.308±0.121 | 0.306±0.123 |
| KNN | Features | 0.358±0.108 | 0.467±0.157 | 0.456±0.149 |
| KNN | NoPhysChem | 0.440±0.138 | 0.463±0.171 | 0.541±0.145 |
| GNB | Ordinal | 0.342±0.127 | 0.358±0.091 | 0.354±0.110 |
| GNB | Onehot | 0.332±0.108 | 0.342±0.126 | 0.334±0.136 |
| GNB | FullSeq | 0.268±0.128 | 0.213±0.052 | 0.234±0.085 |
| GNB | Features | 0.403±0.120 | 0.385±0.135 | 0.393±0.127 |
| GNB | NoPhysChem | 0.398±0.117 | 0.469±0.179 | 0.321±0.094 |
| RF | Ordinal | 0.353±0.139 | 0.337±0.116 | 0.320±0.122 |
| RF | Onehot | 0.296±0.091 | 0.285±0.081 | 0.296±0.104 |
| RF | FullSeq | 0.284±0.099 | 0.300±0.113 | 0.283±0.099 |
| RF | Features | 0.362±0.102 | 0.380±0.094 | 0.370±0.085 |
| RF | NoPhysChem | 0.510±0.125 | 0.446±0.153 | 0.545±0.122 |
| LightGBM | Ordinal | 0.345±0.130 | 0.344±0.123 | 0.353±0.133 |
| LightGBM | Onehot | 0.357±0.115 | 0.293±0.133 | 0.348±0.125 |
| LightGBM | FullSeq | 0.247±0.107 | 0.192±0.081 | 0.305±0.141 |
| LightGBM | Features | 0.373±0.137 | 0.406±0.096 | 0.378±0.122 |
| LightGBM | NoPhysChem | 0.402±0.142 | 0.458±0.161 | 0.433±0.137 |
| XGBoost | Ordinal | 0.336±0.121 | 0.296±0.122 | 0.355±0.134 |
| XGBoost | Onehot | 0.329±0.118 | 0.245±0.115 | 0.385±0.136 |
| XGBoost | FullSeq | 0.275±0.099 | 0.207±0.035 | 0.293±0.104 |
| XGBoost | Features | 0.360±0.117 | 0.386±0.097 | 0.395±0.096 |
| XGBoost | NoPhysChem | 0.368±0.132 | 0.445±0.150 | 0.480±0.145 |
| CatBoost | Ordinal | 0.322±0.130 | 0.314±0.132 | 0.349±0.123 |
| CatBoost | Onehot | 0.334±0.112 | 0.267±0.112 | 0.305±0.098 |
| CatBoost | FullSeq | 0.271±0.107 | 0.244±0.103 | 0.298±0.110 |
| CatBoost | Features | 0.381±0.141 | 0.414±0.106 | 0.385±0.118 |
| CatBoost | NoPhysChem | 0.469±0.147 | 0.455±0.162 | 0.452±0.136 |
| MLP | Ordinal | 0.297±0.123 | 0.301±0.118 | 0.320±0.113 |
| MLP | Onehot | 0.312±0.121 | 0.283±0.118 | 0.336±0.141 |
| MLP | FullSeq | 0.284±0.112 | 0.230±0.102 | 0.271±0.121 |
| MLP | Features | 0.347±0.124 | 0.361±0.126 | 0.383±0.112 |
| MLP | NoPhysChem | 0.407±0.154 | 0.403±0.165 | 0.454±0.158 |

## Per-Class F1 Scores for all Other Encodings

**S4 Table.** Per-class F_1_ for each model under human-only (human), mouse-only (mouse) and mixed (mixed) training with the Ordinal encoding. Classes: LoF = loss-of-function, NnE = no-net-effect, GoF = gain-of-function. Values are seed- and fold-averaged. Mouse and mixed values are compared with human-only using a two-sided Wilcoxon signed-rank test on paired per-run differences (*α* = 0.05); significant improvements (mouse/mixed *>* human) are shown in bold, significant degradations are italicised, and non-significant differences are replaced by a dash (-). The *Mean* and *Median* rows always report their numeric values (the dash rule does not apply to them) and summarise each class column across all models; their significance is assessed per column with a single two-sided Wilcoxon signed-rank test on the pooled paired differences over all runs (all models, seeds and folds), paired by run identity.

|  | LoF |  |  | NnE |  |  | GoF |  |  |
| Model | human | mouse | mixed | human | mouse | mixed | human | mouse | mixed |
|---|---|---|---|---|---|---|---|---|---|
| LR | 0.01 | **0.19** | **0.13** | 0.29 | - | *0.24* | 0.49 | **0.60** | **0.56** |
| SVM-Lin | 0.16 | **0.30** | **0.21** | 0.25 | **0.31** | **0.30** | 0.36 | **0.47** | **0.48** |
| SVM-RBF | 0.23 | *0.00* | *0.10* | 0.45 | **0.53** | **0.52** | 0.57 | *0.12* | *0.40* |
| KNN | 0.22 | *0.20* | - | 0.49 | **0.57** | **0.54** | 0.63 | *0.46* | *0.49* |
| GNB | 0.12 | *0.01* | **0.23** | 0.39 | **0.50** | *0.21* | 0.52 | **0.56** | **0.62** |
| RF | 0.23 | *0.09* | *0.11* | 0.37 | *0.25* | *0.36* | 0.46 | **0.67** | **0.50** |
| LightGBM | 0.19 | - | **0.22** | 0.40 | *0.29* | *0.35* | 0.45 | **0.52** | **0.48** |
| XGBoost | 0.15 | **0.19** | **0.22** | 0.40 | *0.36* | - | 0.45 | *0.34* | - |
| CatBoost | 0.17 | - | - | 0.35 | - | - | 0.45 | - | **0.53** |
| MLP | 0.12 | *0.06* | - | 0.30 | **0.36** | **0.36** | 0.48 | - | - |
| Mean | 0.16 | *0.14* | **0.17** | 0.37 | **0.38** | 0.36 | 0.49 | 0.47 | **0.50** |
| Median | 0.17 | *0.15* | **0.19** | 0.38 | **0.35** | 0.36 | 0.47 | 0.48 | **0.50** |

**S5 Table.** Per-class F_1_ for each model under human-only (human), mouse-only (mouse) and mixed (mixed) training with the Onehot encoding. Classes: LoF = loss-of-function, NnE = no-net-effect, GoF = gain-of-function. Values are seed- and fold-averaged. Mouse and mixed values are compared with human-only using a two-sided Wilcoxon signed-rank test on paired per-run differences (*α* = 0.05); significant improvements (mouse/mixed *>* human) are shown in bold, significant degradations are italicised, and non-significant differences are replaced by a dash (-). The *Mean* and *Median* rows always report their numeric values (the dash rule does not apply to them) and summarise each class column across all models; their significance is assessed per column with a single two-sided Wilcoxon signed-rank test on the pooled paired differences over all runs (all models, seeds and folds), paired by run identity.

|  | LoF |  |  | NnE |  |  | GoF |  |  |
| Model | human | mouse | mixed | human | mouse | mixed | human | mouse | mixed |
|---|---|---|---|---|---|---|---|---|---|
| LR | 0.04 | **0.32** | **0.29** | 0.43 | *0.11* | *0.06* | 0.13 | **0.62** | **0.44** |
| SVM-Lin | 0.20 | **0.33** | **0.29** | 0.31 | *0.11* | *0.08* | 0.35 | **0.48** | **0.43** |
| SVM-RBF | 0.10 | *0.04* | - | 0.45 | **0.51** | **0.52** | 0.51 | *0.08* | *0.41* |
| KNN | 0.36 | *0.23* | *0.27* | 0.46 | **0.64** | **0.59** | 0.64 | *0.43* | *0.49* |
| GNB | 0.10 | **0.29** | **0.26** | 0.40 | *0.36* | *0.25* | 0.50 | *0.38* | - |
| RF | 0.05 | *0.00* | **0.08** | 0.34 | *0.28* | *0.32* | 0.50 | **0.57** | - |
| LightGBM | 0.16 | - | - | 0.41 | *0.37* | - | 0.50 | *0.33* | - |
| XGBoost | 0.07 | **0.15** | **0.16** | 0.44 | - | **0.47** | 0.48 | *0.14* | - |
| CatBoost | 0.11 | - | - | 0.37 | - | *0.32* | 0.53 | *0.35* | *0.50* |
| MLP | 0.11 | - | - | 0.34 | **0.38** | - | 0.49 | *0.34* | - |
| Mean | 0.13 | **0.18** | **0.18** | 0.39 | *0.36* | *0.34* | 0.46 | *0.37* | **0.48** |
| Median | 0.11 | **0.16** | **0.16** | 0.40 | *0.37* | *0.34* | 0.50 | *0.36* | **0.49** |

**S6 Table.** Per-class F_1_ for each model under human-only (human), mouse-only (mouse) and mixed (mixed) training with the FullSeq encoding. Classes: LoF = loss-of-function, NnE = no-net-effect, GoF = gain-of-function. Values are seed- and fold-averaged. Mouse and mixed values are compared with human-only using a two-sided Wilcoxon signed-rank test on paired per-run differences (*α* = 0.05); significant improvements (mouse/mixed *>* human) are shown in bold, significant degradations are italicised, and non-significant differences are replaced by a dash (-). The *Mean* and *Median* rows always report their numeric values (the dash rule does not apply to them) and summarise each class column across all models; their significance is assessed per column with a single two-sided Wilcoxon signed-rank test on the pooled paired differences over all runs (all models, seeds and folds), paired by run identity.

|  | LoF |  |  | NnE |  |  | GoF |  |  |
| Model | human | mouse | mixed | human | mouse | mixed | human | mouse | mixed |
|---|---|---|---|---|---|---|---|---|---|
| LR | 0.05 | *0.02* | **0.16** | 0.32 | **0.52** | - | 0.48 | *0.41* | - |
| SVM-Lin | 0.05 | *0.00* | **0.17** | 0.31 | **0.53** | - | 0.47 | *0.16* | - |
| SVM-RBF | 0.06 | *0.00* | - | 0.42 | **0.54** | **0.51** | 0.43 | *0.00* | *0.39* |
| KNN | 0.11 | *0.00* | - | 0.34 | **0.52** | - | 0.50 | *0.41* | - |
| GNB | 0.24 | *0.00* | **0.28** | 0.32 | *0.04* | **0.33** | 0.24 | **0.60** | *0.09* |
| RF | 0.00 | - | - | 0.33 | **0.42** | - | 0.52 | *0.47* | - |
| LightGBM | 0.05 | **0.15** | **0.12** | 0.32 | *0.03* | *0.31* | 0.36 | - | **0.49** |
| XGBoost | 0.01 | - | - | 0.34 | *0.01* | **0.39** | 0.48 | **0.60** | - |
| CatBoost | 0.04 | - | **0.07** | 0.32 | *0.21* | - | 0.45 | **0.48** | **0.49** |
| MLP | 0.06 | **0.10** | - | 0.37 | - | - | 0.42 | *0.25* | - |
| Mean | 0.07 | *0.03* | **0.10** | 0.34 | *0.31* | **0.35** | 0.44 | *0.38* | 0.43 |
| Median | 0.05 | *0.01* | **0.09** | 0.33 | *0.38* | **0.33** | 0.46 | *0.41* | 0.48 |

**S7 Table.** Per-class F_1_ for each model under human-only (human), mouse-only (mouse) and mixed (mixed) training with the Features encoding. Classes: LoF = loss-of-function, NnE = no-net-effect, GoF = gain-of-function. Values are seed- and fold-averaged. Mouse and mixed values are compared with human-only using a two-sided Wilcoxon signed-rank test on paired per-run differences (*α* = 0.05); significant improvements (mouse/mixed *>* human) are shown in bold, significant degradations are italicised, and non-significant differences are replaced by a dash (-). The *Mean* and *Median* rows always report their numeric values (the dash rule does not apply to them) and summarise each class column across all models; their significance is assessed per column with a single two-sided Wilcoxon signed-rank test on the pooled paired differences over all runs (all models, seeds and folds), paired by run identity.

|  | LoF |  |  | NnE |  |  | GoF |  |  |
| Model | human | mouse | mixed | human | mouse | mixed | human | mouse | mixed |
|---|---|---|---|---|---|---|---|---|---|
| LR | 0.13 | **0.28** | **0.25** | 0.42 | *0.21* | *0.20* | 0.59 | - | *0.56* |
| SVM-Lin | 0.15 | **0.29** | **0.30** | 0.36 | *0.25* | *0.24* | 0.45 | **0.60** | **0.56** |
| SVM-RBF | 0.14 | **0.22** | **0.34** | 0.32 | **0.47** | **0.37** | 0.48 | - | **0.56** |
| KNN | 0.16 | **0.27** | **0.31** | 0.41 | **0.61** | **0.54** | 0.50 | **0.52** | **0.52** |
| GNB | 0.16 | **0.35** | **0.24** | 0.47 | *0.29* | *0.33* | 0.57 | *0.51* | - |
| RF | 0.09 | *0.02* | *0.01* | 0.42 | **0.48** | **0.49** | 0.58 | **0.65** | **0.61** |
| LightGBM | 0.19 | *0.13* | *0.13* | 0.45 | - | - | 0.48 | **0.66** | **0.58** |
| XGBoost | 0.12 | *0.02* | *0.04* | 0.45 | - | **0.54** | 0.51 | **0.65** | **0.60** |
| CatBoost | 0.18 | - | *0.13* | 0.45 | - | - | 0.52 | **0.64** | **0.60** |
| MLP | 0.11 | **0.16** | - | 0.43 | - | **0.48** | 0.50 | - | **0.56** |
| Mean | 0.14 | **0.19** | **0.19** | 0.42 | 0.41 | 0.40 | 0.52 | **0.58** | **0.58** |
| Median | 0.15 | **0.20** | **0.19** | 0.43 | 0.43 | 0.42 | 0.51 | **0.59** | **0.57** |

## Encoding Comparison for All Protein Templates

**S3 Fig.**
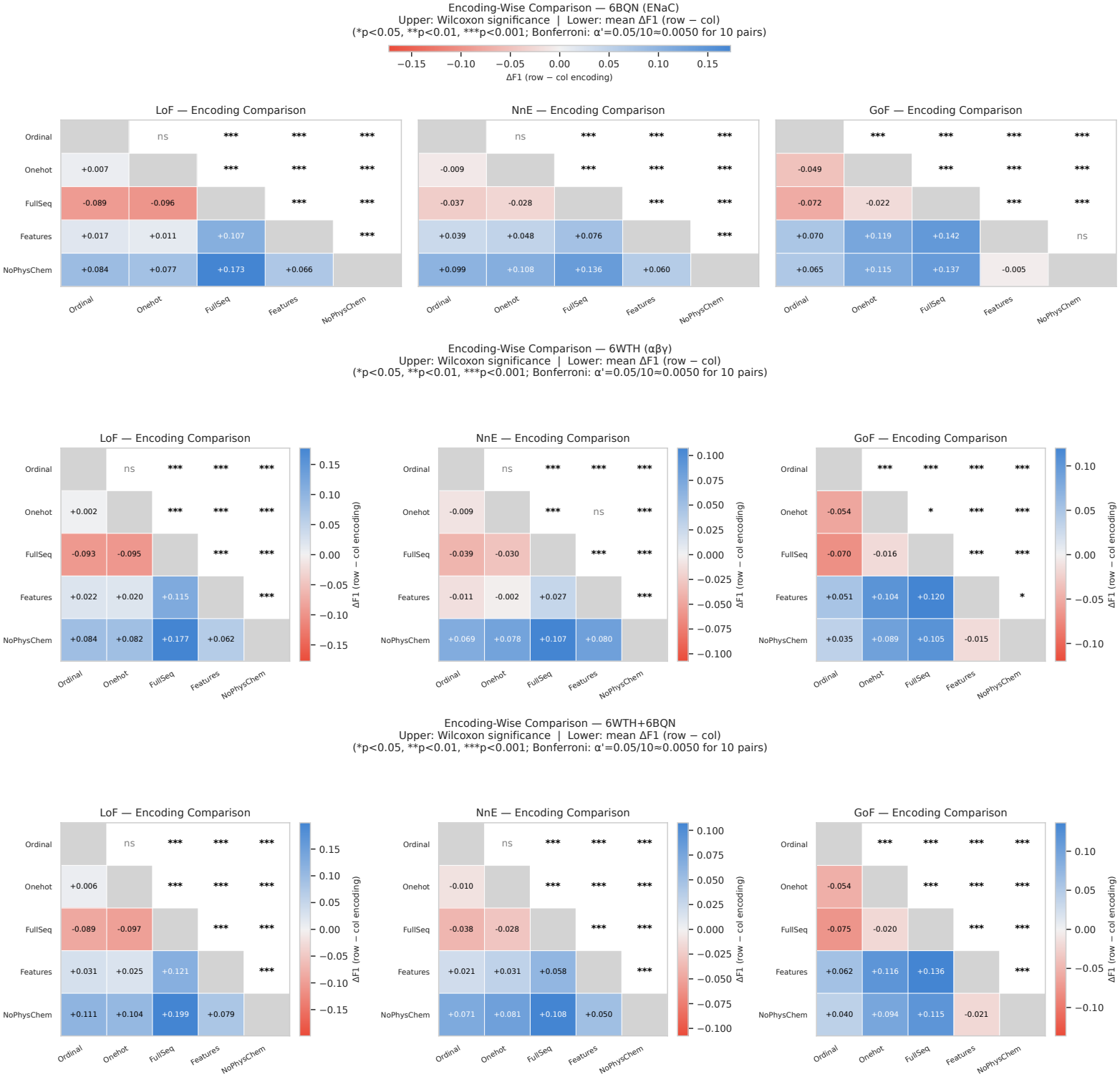
Comparing encodings F_1_ scores for all protein templates. Upper triangle contains Wilcoxon significance, lower triangle mean Δ*F*_1_ between rows and columns.

## Hyperparameters for all Models

**S8 Table.**
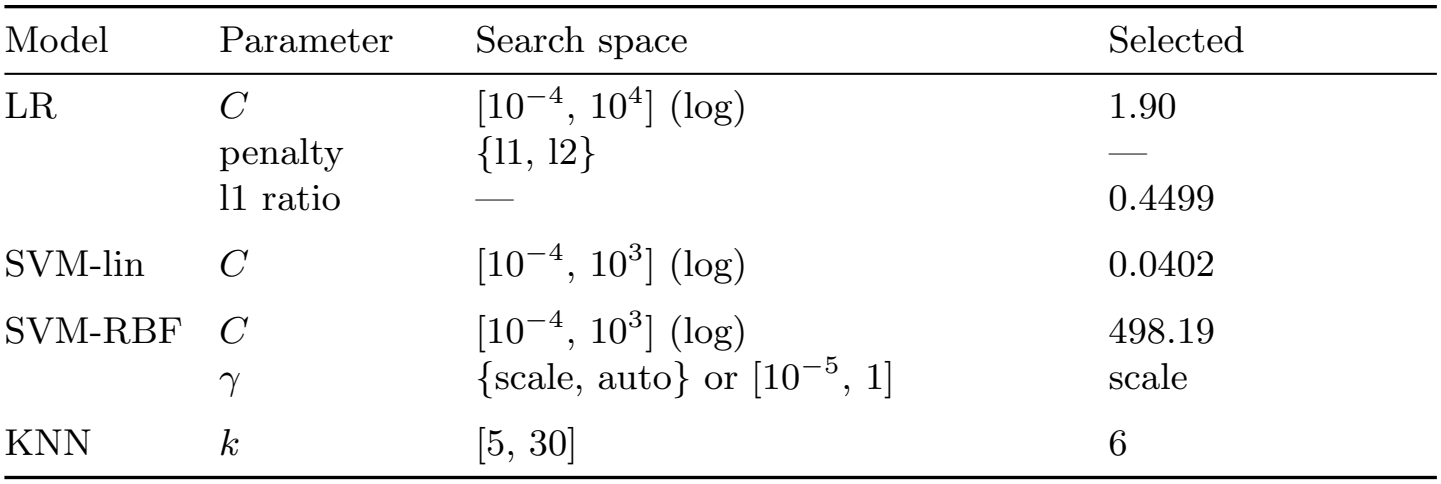
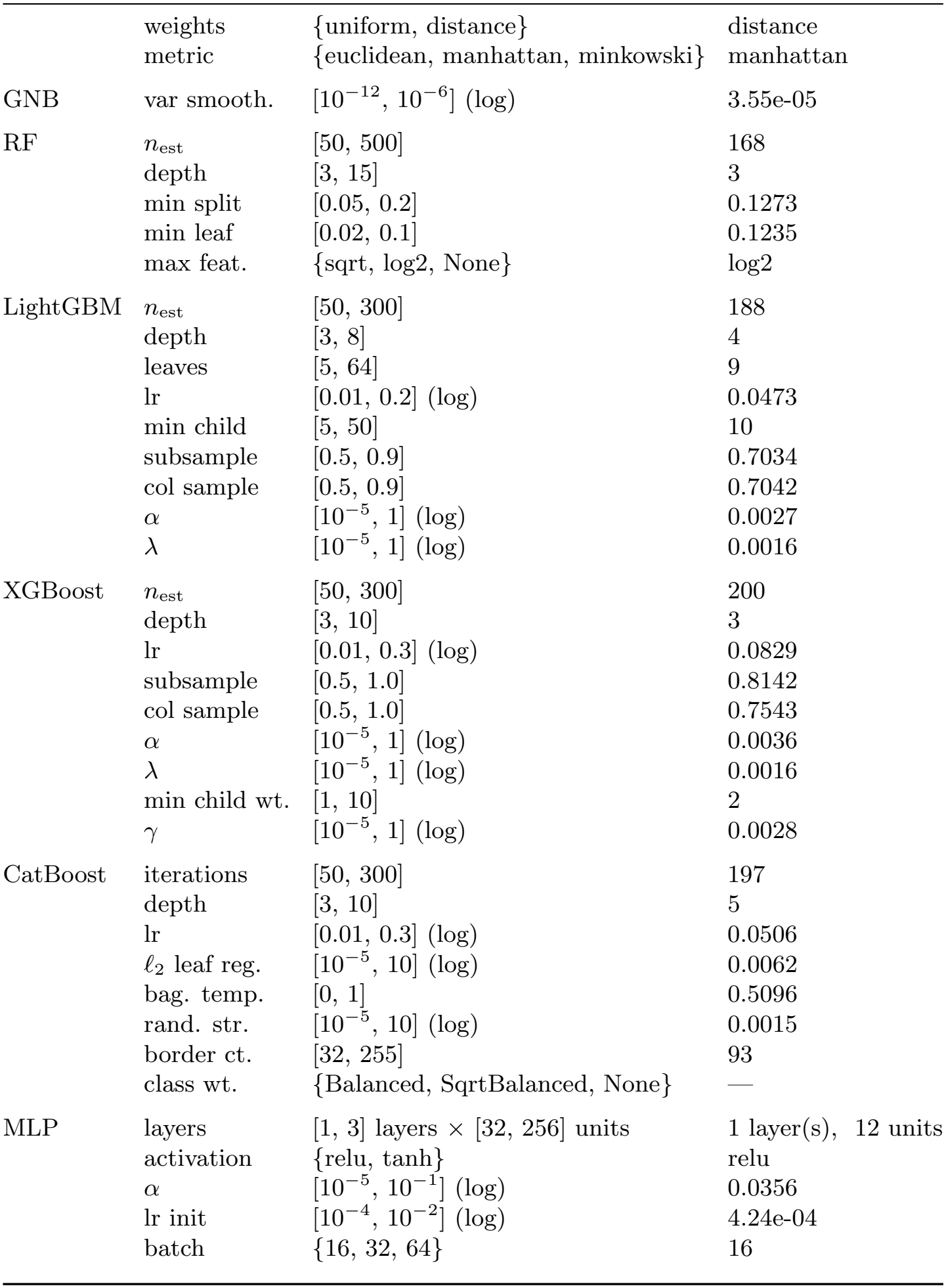
Hyperparameter search spaces and selected values (median across all runs; mixed-training condition) for all ten classifiers with the Features encoding.

| Model | Parameter | Search space | Selected |
|---|---|---|---|
| LR | *C* | [10<sup>−4</sup>, 10<sup>4</sup>] (log) | 1.90 |
|  | penalty | {l1, l2} | — |
|  | l1 ratio | — | 0.4499 |
| SVM-lin | *C* | [10<sup>−4</sup>, 10<sup>3</sup>] (log) | 0.0402 |
| SVM-RBF | *C* | [10<sup>−4</sup>, 10<sup>3</sup>] (log) | 498.19 |
|  | *γ* | {scale, auto} or [10<sup>−5</sup>, 1] | scale |
| KNN | *k* | [5, 30] | 6 |
|  | weights | {uniform, distance} | distance |
|  | metric | {euclidean, manhattan, minkowski} | manhattan |
| GNB | var smooth. | [10<sup>−12</sup>, 10<sup>−6</sup>] (log) | 3.55e-05 |
| RF | *n*<sub>est</sub> | [50, 500] | 168 |
|  | depth | [3, 15] | 3 |
|  | min split | [0.05, 0.2] | 0.1273 |
|  | min leaf | [0.02, 0.1] | 0.1235 |
|  | max feat. | {sqrt, log2, None} | log2 |
| LightGBM | *n*<sub>est</sub> | [50, 300] | 188 |
|  | depth | [3, 8] | 4 |
|  | leaves | [5, 64] | 9 |
|  | lr | [0.01, 0.2] (log) | 0.0473 |
|  | min child | [5, 50] | 10 |
|  | subsample | [0.5, 0.9] | 0.7034 |
|  | col sample | [0.5, 0.9] | 0.7042 |
|  | *α* | [10<sup>−5</sup>, 1] (log) | 0.0027 |
|  | *λ* | [10<sup>−5</sup>, 1] (log) | 0.0016 |
| XGBoost | *n*<sub>est</sub> | [50, 300] | 200 |
|  | depth | [3, 10] | 3 |
|  | lr | [0.01, 0.3] (log) | 0.0829 |
|  | subsample | [0.5, 1.0] | 0.8142 |
|  | col sample | [0.5, 1.0] | 0.7543 |
|  | *α* | [10<sup>−5</sup>, 1] (log) | 0.0036 |
|  | *λ* | [10<sup>−5</sup>, 1] (log) | 0.0016 |
|  | min child wt. | [1, 10] | 2 |
|  | *γ* | [10<sup>−5</sup>, 1] (log) | 0.0028 |
| CatBoost | iterations | [50, 300] | 197 |
|  | depth | [3, 10] | 5 |
|  | lr | [0.01, 0.3] (log) | 0.0506 |
|  | ℓ<sub>2</sub> leaf reg. | [10<sup>−5</sup>, 10] (log) | 0.0062 |
|  | bag. temp. | [0, 1] | 0.5096 |
|  | rand. str. | [10<sup>−5</sup>, 10] (log) | 0.0015 |
|  | border ct. | [32, 255] | 93 |
|  | class wt. | {Balanced, SqrtBalanced, None} | — |
| MLP | layers | [1, 3] layers × [32, 256] units | 1 layer(s), 12 units |
|  | activation | {relu, tanh} | relu |
|  | *α* | [10<sup>−5</sup>, 10<sup>−1</sup>] (log) | 0.0356 |
|  | lr init | [10<sup>−4</sup>, 10<sup>−2</sup>] (log) | 4.24e-04 |
|  | batch | {16, 32, 64} | 16 |

## Notes

### Competing Interest Statement

The authors have declared no competing interest.

